# The contrasting evolutionary forces of isolation and introgression shape the evolutionary history of the enigmatic subspecies *Aphelocoma californica cana*

**DOI:** 10.64898/2026.12.01.770492

**Authors:** Devon A. DeRaad, Margaret E. Schedl, Alana K. Pizarro, John E. McCormack, Rauri C. K. Bowie, Carla Cicero, A. Townsend Peterson, Stepfanie M. Aguillón

## Abstract

Convergent adaptation occurs when divergent populations exposed to the same selective pressures independently evolve the same traits in response, yet evidence of similar phenotypes in geographically isolated populations does not always mean that convergent adaptation has occurred. Here, we investigated a putative case of convergent adaptation in which California Scrub-jays (*Aphelocoma californica*) from small habitat islands at the western edge of the Mojave Desert, described as a distinct subspecies *A. californica cana*, share phenotypic characteristics with Woodhouse’s Scrub-jays (*A. woodhouseii*) from the eastern edge of the Mojave. Because *A. californica cana* is known from only four historical museum specimens (collected 1945–1946), we extracted DNA and sequenced whole genomes from these historical samples plus a combination of historical and modern museum specimens throughout the ranges of *A. californica* and *A. woodhouseii*. We found that all three *A. californica cana* samples sequenced possess admixed ancestry derived from both *A. californica* and *A. woodhouseii*, a result that we verified as robust across a broad suite of user-made decisions throughout the bioinformatic pipeline. Most introgressed ancestry segments in *A. californica cana* individuals were inherited on contemporary timescales (i.e., < 100 generations ago), refuting the idea that this introgression was facilitated mainly via connectivity of pinyon-juniper woodlands across the Mojave during Pleistocene glacial cycles (i.e., 10–40 KYA). In *A. californica cana*, we found a moderately elevated number of private alleles and proportion of the genome in runs of homozygosity (fROH), suggesting increased inbreeding and genetic drift in peripheral isolate populations inhabiting these pinyon-juniper woodlands of the western Mojave. Because inbreeding occurred contemporaneously with introgression from *A. woodhouseii*, we document a complex scenario of partial ROH masking. These results suggest that interspecies introgression can provide short-term fitness benefits by masking ROH and the subsequent expression of recessive deleterious variants, yet those benefits begin to wane if inbreeding continues. Overall, we reveal that interspecies introgression has misled inferences about how evolutionary processes shape biodiversity across the Mojave Desert, an important biogeographic filter-barrier of southwestern North America. Further, we demonstrate that interspecies introgression may play an important role in facilitating the long-term persistence of peripheral isolate populations found in small habitat islands on the edges of species’ distributions.

## Introduction

When geographically separated populations experience similar environmental conditions, they may evolve identical phenotypic changes in response. This phenomenon has been dubbed convergent evolution (Stayton, 2015), which can proceed via identical genomic changes (Stern, 2013) or via alternate genomic pathways (Bolnick et al., 2018). Convergent evolution has now been documented across a range of taxa from microbes to squamates (Sackton & Clark, 2019) and is widely recognized as an example of the power of natural selection to shape biodiversity in consistent and predictable ways. Still, convergent evolution is not the only explanation for the existence of similar phenotypic characteristics in geographically isolated species inhabiting similar conditions. It is also possible that these characters were retained across multiple species from a polymorphic ancestor (i.e., hemiplasy; Avise & Robinson, 2008) or that these traits result from introgression across species boundaries (Hibbins et al., 2020). Distinguishing between these divergent evolutionary processes, which are capable of generating identical patterns of phenotypic diversity, is crucial for understanding how evolution repeatedly generates convergent phenotypes (e.g., Edelman et al., 2019; Rodriguez et al., 2018).

Further complicating efforts to understand how specific evolutionary mechanisms create convergent phenotypes stems from most biodiversity and systematics research focusing on common, widespread species. Widespread species are easier to sample, and as a result, are more likely to be represented in natural history collections with high-quality frozen tissue samples (Boakes et al., 2010; E. B. Linck & Cadena, 2025). Because of this bias, the evolutionary dynamics of rare and range-restricted populations often remain mysterious, even if they display interesting or unexpected phenotypic traits that would provide excellent fodder for evolutionary genomics studies. One solution to this problem is the use of historical museum specimens to represent populations that would otherwise be unavailable (i.e., lacking modern frozen tissue samples; Bruxaux et al., 2018; Jiang et al., 2025; Shannon et al., 2025; Tsai et al., 2019). While extracting DNA from historical material is a challenging process that results in reduced DNA fragment size profiles, increased post-mortem DNA damage, and increased risk of contamination (Rowe et al., 2011; Tsai et al., 2020), historical museum specimens represent a crucial opportunity to incorporate poorly known taxa into modern genomic studies of biodiversity (Benham & Bowie, 2023; Billerman & Walsh, 2019; Raxworthy & Smith, 2021; Settlecowski et al., 2023).

One intriguing use-case for studying convergent evolution using museum genomics is presented by *Aphelocoma* scrub-jays (*A. coerulescens*, *A. woodhouseii*, *A. californica*, and *A. insularis*), which have been a frequent focus of research in ecology (Summers et al., 2024; Yeatts et al., 2025), evolution (Cheek et al., 2022, 2026; DeRaad et al., 2022; Nguyen et al., 2026), and genomics (N. Chen et al., 2016; Edwards et al., 2025). Despite this extensive research attention, DNA has only been sequenced from 13 out of the 14 currently recognized Scrub-jay subspecies (Curry et al., 2020, 2024; Semple Delaney & Cheek, 2022; Woolfenden & Fitzpatrick, 2020). Missing from all previous genomic studies is the enigmatic and range-restricted subspecies of California Scrub-jay, *Aphelocoma californica cana*. *A. californica cana* was described by Pitelka (1951), based on four museum specimens collected in 1945 and 1946. Of these four specimens, three were collected from Eagle Mountain in Riverside County, California (Table 1), plus a fourth collected from Alaska in northern Baja, Mexico (Pitelka, 1951). These peripheral isolate populations characterize the extreme eastern extent of the distribution of *A. californica* (Fig. 1A). Pitelka (1951) described these four specimens as “clearly a differentiate of” *A. californica*, but said that they approached Woodhouse’s Scrub-jay (*Aphelocoma woodhouseii*) in phenotype because of their “strikingly lighter, duller, and less purplish” plumage compared with all other *A. californica* populations. Pitelka (1951) surmised that these convergent phenotypic traits evolved due to “parallel selective influence” because *A. californica cana* and *A. woodhouseii* both inhabit “outposts of the piñon-juniper woodland on the periphery of the Mojave Desert.”

**Figure 1.**
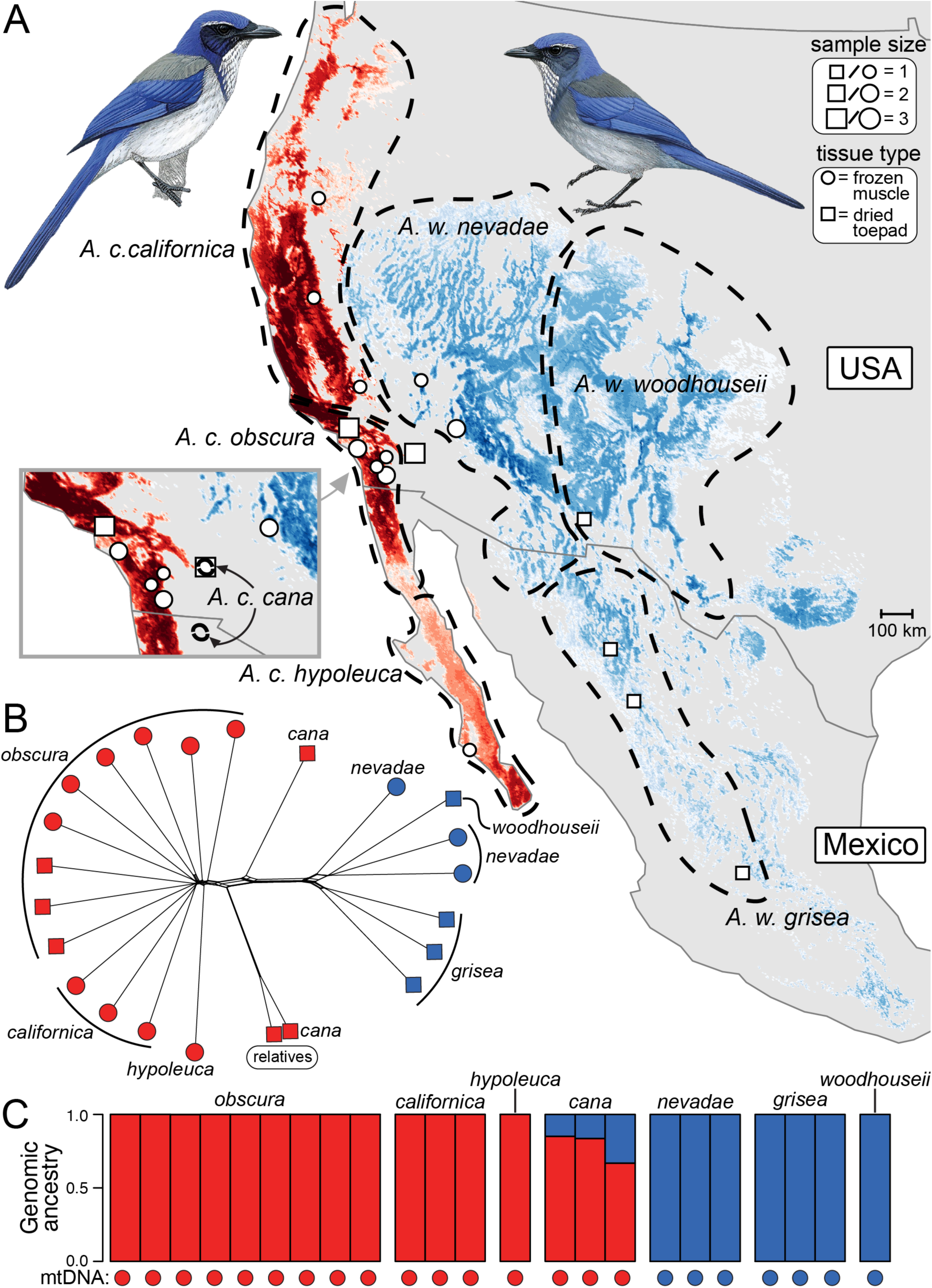
Sampling map and landscape genetic analyses demonstrating the geographic extent of our genomic sampling and the genetic relatedness among all sequenced individuals. **A)** The distribution of *Aphelocoma californica* is shown in red and *A. woodhouseii* in blue. Darker colors indicate greater year-round abundance. Subspecies boundaries are shown with dashed lines. **B)** An unrooted phylogenetic network displays the genetic distance between all 23 samples. Each sample is represented by a single symbol, with color displaying species identity and shape corresponding to tissue type. The two samples identified as first-degree relatives (MVZ 94204 and MVZ 94205) are labeled. **C)** A bar plot displaying the ancestry proportions in each sample at *K*=2, where red corresponds to *A. californica* ancestry and blue corresponds to *A. woodhouseii* ancestry. The dot beneath each bar corresponds to mitochondrial ancestry identified using a complete mitogenome alignment.

**Table 1.** Sampling information for all 23 unique samples plus one technical replicate (MLZ 68851; marked with *). ‘collection’ refers to the museum collection where the vouchered specimen resides for each sample. ‘mean DOC’ is the mean depth of coverage calculated on the final filtered SNP dataset. Percentage of missing genotypes is also calculated on the final filtered SNP dataset.

| **collection** | **catalog #** | **tissue #** | **collected** | **tissue type** | **sequencing approach** | **species** | **subspecies** | **sex** | **locality** | **latitude** | **longitude** | **% reads mapped** | **mean DOC** | **% missing genotypes** |
|---|---|---|---|---|---|---|---|---|---|---|---|---|---|---|
| MVZ | 93535 | - | 1945 | dried toepad | paired-end 50bp | *californica* | *cana* | female | Eagle Mountain, CA, USA | 33.8537 | -115.4818 | 93.2 | 13.9 | 2.8 |
| MVZ | 94205 | - | 1945 | dried toepad | paired-end 50bp | *californica* | *cana* | female | Eagle Mountain, CA, USA | 33.8569 | -115.4815 | 97.1 | 13.9 | 2.6 |
| MVZ | 94204 | - | 1945 | dried toepad | paired-end 50bp | *californica* | *cana* | male | Eagle Mountain, CA, USA | 33.8569 | -115.4815 | 97 | 9.7 | 5.0 |
| MLZ | 50478 | - | 1949 | dried toepad | paired-end 50bp | *woodhouseii* | *grisea* | male | La Junta, Chihuahua, MX | 28.3833 | -107.0500 | 94.7 | 11.1 | 4.5 |
| MLZ | 27904 | - | 1940 | dried toepad | paired-end 50bp | *woodhouseii* | *grisea* | male | Lagos De Moreno, Jalisco, MX | 21.2832 | -101.9340 | 97.5 | 12.3 | 2.5 |
| MLZ | 19203 | - | 1937 | dried toepad | paired-end 50bp | *woodhouseii* | *grisea* | male | Ojito, Durango, MX | 26.7426 | -106.0529 | 97.2 | 13.8 | 2.4 |
| MLZ | 68851* | B-303 | 2014 | dried toepad | paired-end 50bp | *woodhouseii* | *woodhouseii* | male | Burro Peak, NM, USA | 32.5379 | -108.4678 | 97.8 | 10.9 | 2.4 |
| MLZ | 68851* | B-303 | 2014 | frozen muscle | paired-end 50bp | *woodhouseii* | *woodhouseii* | male | Burro Peak, NM, USA | 32.5379 | -108.4678 | - | - | - |
| FMNH | 334080 | AMY87-077 | 1987 | frozen muscle | paired-end 150bp | *woodhouseii* | *nevadae* | male | Kingman, AZ, USA | 34.9000 | -113.8841 | 93.6 | 27.1 | 0.2 |
| FMNH | 334081 | AMY87-078 | 1987 | frozen muscle | paired-end 150bp | *woodhouseii* | *nevadae* | female | Kingman, AZ, USA | 34.9000 | -113.8841 | 95.3 | 31.5 | 0.2 |
| FMNH | 334096 | ATP87-077 | 1987 | frozen muscle | paired-end 150bp | *woodhouseii* | *nevadae* | male | Mt. Charleston, NV, USA | 36.2500 | -115.6288 | 98.5 | 7.9 | 6.8 |
| MLZ | 56723 | - | 1954 | dried toepad | paired-end 50bp | *californica* | *obscura* | male | Chilao campground, CA, USA | 34.3338 | -118.0247 | 96.9 | 12.7 | 2.5 |
| MLZ | 65019 | - | 1963 | dried toepad | paired-end 50bp | *californica* | *obscura* | female | Occidental College, CA, USA | 34.1266 | -118.2100 | 97.5 | 13.1 | 1.9 |
| MLZ | 65020 | - | 1963 | dried toepad | paired-end 50bp | *californica* | *obscura* | female | Altadena, CA, USA | 34.1897 | -118.1303 | 97.7 | 12.9 | 2.0 |
| FMNH | 333971 | ATP87-207 | 1987 | frozen muscle | paired-end 150bp | *californica* | *californica* | male | Calaveras County, CA, USA | 38.1212 | -120.6596 | 97.1 | 17.9 | 0.7 |
| FMNH | 342053 | ATP88-21 | 1988 | frozen muscle | paired-end 150bp | *californica* | *obscura* | female | Whale Peak, CA, USA | 33.0000 | -116.3333 | 97.8 | 18.8 | 0.8 |
| FMNH | 342054 | ATP88-22 | 1988 | frozen muscle | paired-end 150bp | *californica* | *obscura* | female | Whale Peak, CA, USA | 33.0000 | -116.3333 | 98 | 9.9 | 4.0 |
| FMNH | 342072 | ATP88-41 | 1988 | frozen muscle | paired-end 150bp | *californica* | *obscura* | female | San Diego County, CA, USA | 33.2200 | -116.7500 | 97 | 6.8 | 11.9 |
| FMNH | 342022 | ATP88-74 | 1988 | frozen muscle | paired-end 150bp | *californica* | *obscura* | female | Palm Desert, CA, USA | 33.5833 | -116.4667 | 97.4 | 21.9 | 0.5 |
| FMNH | 334039 | AMY87-092 | 1987 | frozen muscle | paired-end 150bp | *californica* | *obscura* | male | Orange County, CA, USA | 33.7000 | -117.6167 | 95.6 | 28.7 | 0.1 |
| FMNH | 334041 | AMY87-094 | 1987 | frozen muscle | paired-end 150bp | *californica* | *obscura* | female | Orange County, CA, USA | 33.7000 | -117.6167 | 92.8 | 16.9 | 0.9 |
| MVZ | 195411 | ZRH 250 | 2008 | frozen muscle | paired-end 150bp | *californica* | *californica* | male | Freeman Canyon, CA, USA | 35.6524 | -118.0092 | 98.6 | 23.5 | 0.3 |
| MVZ | 193641 | PMB 2110 | 2021 | frozen muscle | paired-end 150bp | *californica* | *californica* | male | Shasta National Forest, CA, USA | 41.2734 | -121.5078 | 98.1 | 16.5 | 0.8 |
| FMNH | 343436 | MXJ-295 | 1989 | frozen muscle | paired-end 150bp | *californica* | *hypoleuca* | female | Bahia Magdalena, Baja Sur, MX | 24.5533 | -111.7550 | 97.7 | 30.2 | 0.2 |

No specimens from this subspecies have been deposited in global natural history collections since 1946. Nonetheless, other authors have revisited this putative case of convergent evolution. Specifically, Peterson (1990) carefully examined hundreds of *A. californica* specimens and suggested that shared phenotypic characteristics between *A. californica cana* and *A. woodhouseii* resulted from “genetic interaction… in spite of the wide expanse of desert separating them.” Peterson (1991) subsequently estimated that 0.34% – 1.25% of all *A. californica* individuals display some level of phenotypic intergradation with *A. woodhouseii*, and suggested that the isolated *A. californica cana* population on Eagle Mountain is “a mixture of the two forms (*A. californica* and *A. woodhouseii*), either through hybridization or due to historical intermediacy.” Alas, contemporary attempts to secure modern museum specimens and frozen tissue samples from the *A. californica cana* population on Eagle Mountain have been unsuccessful due to challenging terrain and low population densities (A. T. Peterson unpubl. data). Therefore, the evolutionary mechanisms underlying this contentious potential case of convergent adaptive evolution (e.g., convergent adaptation versus historical intergradation versus contemporary hybridization) have remained shrouded in mystery for decades.

Here, we use modern molecular approaches to sequence whole genomes from three out of four existing *A. californica cana* museum specimens, plus a mixture of historical (i.e., DNA derived from dried toepads) and contemporary (i.e., DNA derived from frozen tissue) specimens across the ranges of *A. californica* and *A. woodhouseii*. These genomic data hold the promise of finally revealing the evolutionary mechanisms that generated the convergent phenotypic traits present in *A. californica cana* on the western edge of the Mojave Desert and populations of *A. woodhouseii* inhabiting the eastern edge of the Mojave. Specifically, we test whether these shared phenotypic traits result from convergent evolution, as suggested by Pitelka (1951), or genetic connectivity, as suggested by Peterson (1990). If genetic connectivity occurs, we seek to distinguish between the competing hypotheses of contemporary hybridization due to ongoing migration across the Mojave Desert versus historical intermediacy dating to pinyon-juniper forest connectivity during Pleistocene glacial cycles (10KYA – 40KYA; Cicero, 1996; Peterson, 1991). Further, we investigate the evolutionary role that gene flow plays in peripheral isolate populations. Overall, this study demonstrates the promise of historical museum specimens as valuable resources for generating genomic data from rare and range-restricted taxa, with the goal of resolving longstanding evolutionary mysteries.

## Methods

### Distribution and sample mapping

We downloaded distributional data from eBird for both *A. californica* and *A. woodhouseii* via the R package *ebirdst* v3.2022.3 (Strimas-Mackey et al., 2021). Because neither species is migratory, we represented the distribution of each species using the mean annual abundance at a resolution of three kilometers. We manually outlined the range of each sampled subspecies following the currently accepted subspecies taxonomy (Curry et al., 2020, 2024).

### Generating genomic data from frozen tissue samples

For samples that had frozen tissue available from natural history collections (*N* = 14; Table 1), we extracted genomic DNA from ∼10-50 mg of tissue using the Macherey-Nagel NucleoMag Tissue kit, automated for use on an Eppendorf epMotion 5075 TMX liquid handling robot. Specifically, samples were digested with Buffer T1 and Proteinase K in a deep well microplate for a minimum of 2 hours at 56°C. Digested lysate was transferred to the epMotion robot, and the lysate was bound to magnetic B-Beads with Binding Buffer MB2. Samples then underwent a series of washes using MB3 Wash Buffer, MB4 Wash Buffer, and 80% ethanol, and were dried at 56°C for 15 minutes to remove excess ethanol. Genomic DNA was then eluted with heated MB6 Elution Buffer (5mM Tris-HCl, pH 8.5) at 56°C and incubated for a minimum of 5 minutes on a vortexer at 1200 rpm. DNA was quantified with a Qubit fluorometer (Thermofisher Scientific).

For these frozen tissue-derived DNA extracts, whole-genome libraries were prepared using a tagmentation-based approach (SeqWell kit) following the manufacturer’s specifications. In brief, gDNA was normalized and sample-specific i7 indexes were ligated. Samples were combined across projects and 24 individuals were pooled at a time at equimolar ratios, with a specific i5 index per pool. Finalized library pools were then quantified on a BioAnalyzer and sequenced with paired-end (PE) 150 base-pair reads on an Illumina sequencer.

### Generating genomic data from historical museum specimens

For museum samples with no corresponding frozen tissue samples available (N = 10; Table 1), we extracted genomic DNA from tissue shaved from the toepad of the museum study skin (Salis et al., 2026; Tsai et al., 2020). All historical samples were processed in a dedicated clean room reserved for working with historical DNA derived from museum specimens. For each specimen, we used a sterile surgical blade to shave off a small (∼20 mg) piece of tissue. We then washed the tissue in 100% ethanol for five minutes, followed by 1x Saline-Tris-ethylenediaminetetraacetic acid (EDTA) buffer (100 mM NaCl, 10 mM Tris-HCl (pH 8.0), and 1 mM EDTA) for 5 minutes on a rotisserie mixer. Tissue was then digested in 180ul Animal Tissue Lysis Buffer (ATL) and 20ul Proteinase K (Qiagen) at 56°C in a Thermomixer (Thermofisher Scientific) rotating at 1000 rpm overnight. We added an additional 20ul Proteinase K and performed manual sample disruption with a single-use pestle as needed for difficult to digest samples. We centrifuged digested samples to pellet debris, and the supernatant was used for phenol:chloroform extraction. Equal volume Phenol:Chloroform:Isoamyl alcohol was added to each supernatant, mixed, and centrifuged at 14,000 rpm for 15 minutes. The aqueous phase was transferred for DNA precipitation, and 0.1x volume of 3M NaOAc plus 2x cold 100% ethanol were added. Samples were mixed and stored at −20°C overnight. DNA was precipitated via centrifugation at 14,000 rpm for 30 minutes at 4°C. The resulting pellet was washed twice with cold 70% ethanol, then dried for 2 hours on the bench. The DNA was resuspended in 100ul of 10mM Tris HCl buffer and cleaned with a 4x SPRI bead clean-up, using a final elution volume of 50ul. We partially repaired the damaged historical DNA using the New England Biolabs (NEB) PreCR DNA Repair kit following the manufacturer’s instructions for the sequential protocol, followed by a 5x SPRI bead cleanup. DNA was then quantified using a Qubit fluorometer.

We prepared genomic libraries from these degraded DNA extractions using the Integrated DNA Technologies (IDT) xGen™ ssDNA and Low-Input DNA Library Preparation Kit following manufacturer’s instructions with slight modifications. For these historical samples we used 10ng DNA as input and no sonication, as the input DNA fragments averaged just 100 base-pairs in length. To account for this fragmented DNA, we modified the cleanup steps by performing the post-extension cleanup with a 1.8x bead ratio, the post-ligation and post-PCR cleanups with a 1.6x bead ratio. Because of low DNA input, we used nine PCR cycles for index addition and amplification, following manufacturers instructions. We quantified library concentrations using a Qubit fluorometer and library sizes using a Bioanalyzer High Sensitivity DNA Chip (Agilent Technologies), before pooling samples equimolarly across multiple projects. Pooled libraries were loaded onto 10B 100-cycle flow cells, which were run on an Illumina NovaSeq X Plus machine housed at the Oklahoma Medical Research Facility. This approach generated barcoded, paired-end 50 base-pair reads for each sample to avoid read-through into the flow cell.

### Read mapping and SNP calling

We implemented a custom data-processing pipeline that involved four separate data treatment schemes with comprehensive testing to ensure that our biological interpretations were not being skewed by technical artifacts (see Figure S1 for a comprehensive overview of this bio-informatic pipeline). We began by cleaning the reads from each sample using *fastp* v0.23.4 (S. Chen et al., 2018) to remove adapters, perform read correction, and remove any trimmed reads that were < 50% of the expected length (i.e., <75 base-pairs for PE150 reads and <25 base-pairs for PE50 reads). We then mapped cleaned reads to the reference genome for each sample using either *bwa* (command ‘mem’; Li & Durbin, 2009) v2.2.1 or *Bowtie2* v2.4.2 (Langmead & Salzberg, 2012). Subsequently, we used *Picard* v3.3.0 (Broad Institute, 2019) to add read groups, remove duplicates, and quantify insert sizes in the mapped BAM files. We then used *SAMtools* v1.15 (Li et al., 2009) to remove reads with a mapped insert size less than the expected length of a single read (i.e., < 150 base-pairs for PE150 reads and < 50 base-pairs for PE50 reads) which are likely to be spuriously mapped. For degraded historical samples, we used the program *mapDamage* v2.4.2 (Jónsson et al., 2013) to quantify stereotypical signatures of DNA degradation such as excess C > T misincorporations at the 5’ ends of sequences and G > A misincorporations at 3’ ends (Ginolhac et al., 2011), and down-scaled the quality scores of these putatively damage-derived base-calls in the resulting BAM file for each of the historical samples. We then used the *BCFtools* v1.11 (Danecek et al., 2021) commands ‘mpileup’ and ‘call’ to call genotypes at every site in the genome for each sample, specifying a maximum depth of 200 reads, a minimum mapping quality of 10, and that insertions and deletions should be skipped. We used *BCFtools* to filter the resulting all-sites VCF (variant call format) file for each individual to exclude genotypes with <1/3x or >3x the average genome-wide depth of coverage for that individual and exclude genotypes with a quality score <20. Finally, we used *BCFtools* ‘merge’ to merge the all-sites VCF files from each individual into a single multi-sample VCF, and subsequently used *VCFtools* v0.1.17 (Danecek et al., 2011) to retain only bi-allelic SNPs with <=10% missing data and a minimum minor allele count of 3.

### Investigating potential batch effects and bioinformatic artifacts

Because our frozen tissue samples and historic toepad samples generated different DNA fragment size profiles and were sequenced with different read lengths (150PE vs 50PE, respectively), we performed extensive bioinformatic testing to ensure that batch effects were not biasing our biological conclusions. To do this, we repeated the entire read-mapping, SNP calling, and population genetic analysis pipeline outlined above, four separate times, with different combinations of read-mapping algorithms and reference genomes (two reference genomes × two read-mappers = four separate pipelines; Fig. S2-S4). We used either an ingroup (California Scrub-jay; *A. californica*; GenBank assembly ‘GCA_028536675.1’; DeRaad et al., 2023) or an outgroup congeneric (Florida Scrub-jay; *A. coerulescens*; GenBank assembly ‘GCA_041296385.2’; Romero et al., 2024) reference genome and varied the algorithm used for read mapping between *bwa* and *Bowtie2. Bowtie2* is known to map reads more conservatively, with higher sensitivity using default parameters, and has been recommended for use with historic and ancient DNA samples (Poullet & Orlando, 2020). This replicated pipeline revealed that the toepad-derived historical DNA samples are not more similar to one another genetically than expected based on biogeographic patterns (Fig. S5-S8). This suggests that, regardless of the choice of reference genome or read-mapping algorithm, biological signal overwhelms any technical artifacts or batch effects associated with sample age (historical versus modern) and sequence length (50PE versus 150PE). This conclusion was further validated by the close genetic relationship recovered between our technical replicate (*A. woodhouseii* sample MLZ 68851 was processed with both frozen muscle tissue and dried toepad tissue derived from the same individual), which clustered tightly in all analyses regardless of bioinformatic approach (Fig. S5-S8).

Overall, we detected little difference in read-mapping performance between the two reference genomes (Fig. S2; Table S1), but we did detect a significant decrease in the percentage of paired-end 50 base-pair reads mapped when using *Bowtie2* versus *bwa* (Fig. S3). Because pipelines using *bwa* generated more read mapping, more SNPs, and lower genetic divergence between our technical replicate (Fig. S5-S8), we determined that the less sensitive read-mapping approach of *bwa* delivered more robust and accurate results than *Bowtie2*. When reads were mapped with *bwa*, we detected nearly identical read-mapping percentages (Table S1), numbers of SNPs recovered, and genetic divergence between our technical replicate (Fig. S5-S6), regardless of the reference genome used. Therefore, we defaulted to using the more contiguous Florida Scrub-jay reference genome and *bwa* for read-mapping to generate the SNP dataset used in all downstream analyses presented in the main text of this paper.

For analyses presented in the main text, we removed the technical replicate with lower sequencing depth (the frozen tissue for sample MLZ 68851) from the SNP dataset generated with *bwa* and the Florida Scrub-jay reference genome. We then removed any SNPs that became invariant following the removal of sample B-303 using the R package *SNPfiltR* v1.0.2 (DeRaad, 2022). This resulted in a filtered SNP dataset containing 23 unique samples, 9,419,028 SNPs, and 2.44% missing genotypes. Per-sample missing data and depth of coverage values are reported in Table 1.

### Population genetic analyses

We used our filtered SNP dataset to construct an unrooted phylogenetic network for visualizing the genetic distance between all samples in the dataset. We calculated pairwise Nei’s Genetic Distance (Nei, 1972) between all samples using our filtered SNP dataset as input for the R package *StAMPP* v1.6.3 (Pembleton et al., 2013). We then visualized these pairwise genetic distances as a neighbor-net using the program *SplitsTree4* v4.19.2 (Huson & Bryant, 2006).

To identify potential familial relationships among the individuals that we sequenced, we used our filtered SNP dataset as input for *PLINK* v2.0.0 (Chang et al., 2015) to construct a kinship matrix. We used the flag ‘--make-king-table’ to calculate the KING robust kinship estimator (Manichaikul et al., 2010) between all samples. All pairwise comparisons were <0.02, suggesting no familial relatedness, except for *A. californica cana* samples MVZ 94204 and MVZ 94205 which had a kinship coefficient of 0.29, near the expected value of 0.25 for first-degree (e.g., parent/offspring) relationships (Fig. S9).

To estimate genome-wide ancestry proportions explicitly, we first thinned our filtered VCF file to one SNP per 5kb using the R package *SNPfiltR* (resulting in a filtered, unlinked SNP dataset of 23 samples, 201,511 SNPs and 2.76% missing genotypes). We then used this filtered, unlinked SNP dataset as input for the program *ADMIXTURE* v1.3.0 (Alexander et al., 2009). We allowed the number of discrete ancestry bins (*K*) to vary from 1-10, and the optimal *K* value based on cross-validation was determined to be *K*=1 (Fig. S10). Because *K*=1 is not informative, we present the results for the second-best *K* value, *K*=2. To address potential bias in the results of unsupervised clustering by including closely related individuals (Rodríguez-Ramilo & Wang, 2012), we repeated our *ADMIXTURE* analysis with one of the two samples identified as first-degree relatives removed from the dataset (94204; Fig. S9), which confirmed that the estimated ancestry proportions are robust to this potentially confounding factor (Fig. S11).

We assessed mitochondrial ancestry by extracting the mitochondrial scaffold identified in the Florida Scrub-jay genome assembly (scaffold ‘NC_051467.1’; GenBank assembly ‘GCA_041296385.2’) from the final BAM file for each individual. Manual inspection of individual BAM files using the *Integrative Genomics Viewer* v2.16.1 (IGV; Thorvaldsdóttir et al., 2013) revealed ∼300x – ∼10,000x coverage on this mitochondrial scaffold across our samples, meaning that all mitochondrial genotypes were subsequently excluded from our SNP calling pipeline due to the maximum 3x average genome wide depth of coverage filter imposed on all genotypes. Therefore, we used the isolated mtDNA reference scaffold BAM file to call mitochondrial genotypes. To do this, we used *BCFtools* commands ‘mpileup’ and ‘call’, with the flag ‘--ploidy 1’ to accurately call genotypes for the entire haploid mitochondrial genome. We then used *BCFtools* ‘consensus’ to create a ‘.fasta’ file representing the consensus haploid sequence of the entire mitochondrial genome for each individual. We performed multi-sequence alignment using the function ‘AlignSeqs’ from the R package *DECIPHER* v2.30.0 (Wright, 2024), which resulted in a 16,916 base-pair whole mitogenome alignment shared across all samples. We used the R package *pegas* v1.2 (Paradis, 2010) to construct a haplotype network and reveal breaks in mitochondrial ancestry.

### Estimating the timing of gene flow in A. californica cana

Population genetic analyses revealed that *A. californica cana* samples exhibit admixed ancestry. To estimate the timing of admixture events, we first used local ancestry inference to assign genetic ancestry into discrete tracts along each chromosome corresponding to whether it was derived from *A. californica* or *A. woodhouseii*. To do this, we used a custom modified pipeline based on the *ancestryinfer* pipeline from Schumer et al., (2020) to perform ancestry inference using the program *ancestryHMM* v1.0.2 (Corbett-Detig & Nielsen, 2017). We used our filtered SNP dataset (23 unique samples, 9,419,028 bi-allelic SNPs, with 2.44% missing genotypes) and developed a custom bash script using mainly the *BCFtools* commands ‘view’ and ‘query’ to construct an appropriate input file for *ancestryHMM*. This requires allele depth information at each site in the genome across a ‘reference panel’ for each parental species and for each putative hybrid individual for which ancestry will be inferred. For the *A. californica* reference panel, we used all sequenced *A. californica* individuals except for the three *A. californica cana* individuals, and for the *A. woodhouseii* reference panel we used all sequenced *A. woodhouseii* individuals (Table 1). Following the *ancestryinfer* pipeline, we then restricted our analysis to ancestry-informative markers (AIMs), which we classified as SNPs where the proportion of reads supporting alternate alleles between the two reference panels was >0.9, leaving us with 27,052 genome-wide AIMs. We then converted the distance between each remaining SNP from base-pairs to centimorgans using a uniform avian recombination rate of 3.57 centimorgans per megabase (cM/Mb) (Botero-Castro & Wolf, 2026). This formatted file was then used as input for *ancestryHMM*. We first tested ancestry inference using three *A. californica* individuals and three *A. woodhouseii* individuals, to ensure that parental ancestry could be accurately inferred. In these tests, we specified priors that 99.9% of ancestry came from the correct parent 100,000 generations ago, while 0.1% of ancestry came from the other parental species 100 generations ago. Further, we simulated an artificial F1 hybrid by manually combining the read counts from two interspecific individuals. For this test, we specified priors stating that 50% of ancestry came from one parent 100,000 generations ago, while 50% of ancestry came from the other parental species 1 generation ago. These test scenarios were used to validate the accuracy of our approach. Overall, ancestry was inferred with a high level of accuracy in *A. californica* (99.5% – 99.9%; Fig. S13), *A. woodhouseii* (99.8% – 100%; Fig. S14), and our artificial F1 hybrid (99.6%; Fig. S15). Following this extensive validation, we inferred ancestry in each putative hybrid *A. californica cana* individual using the proportion of *A. woodhouseii* ancestry estimated by *ADMIXTURE* for that individual as the prior value, and using a prior estimate of 100 generations since the *A. woodhouseii* ancestry pulse.

To call ancestry segments across each chromosome, we used the ancestry probabilities output by *ancestryHMM*, and discretized ancestry calls into homozygous *A. californica*, homozygous *A. woodhouseii*, or heterozygous if a single state had a probability >0.95. AIMs where no single state had a probability >0.95 were excluded. We considered ancestry segments as beginning with the first AIM on each chromosome, and extending along the chromosome until reaching an AIM with a conflicting ancestry state. These discretized, continuous ancestry segments were used for visualization with the R package *ggplot2* v3.5.1 (Wickham et al., 2020). Further, we used these ancestry segments to estimate the timing of *A. woodhouseii* introgression into *A. californica cana*. Because recombination predictably decreases the size of ancestry blocks on a per-generation basis (see Curti et al., 2025; Robinson et al., 2021), we used our estimate of 3.57 cM/Mb (Botero-Castro & Wolf, 2026) to compute the age of every introgressed chunk of *A. woodhouseii* ancestry present in the three *A. californica cana* individuals. To do this step, we used the formula from Stoffel et al., (2021): (100/(2×*g*))cM / 3.57 cM/Mb = *x*; where *g* = the number of generations since introgression and *x* = the length of an ancestry segment in Mb. For each ancestry segment assigned to *A. woodhouseii* in the genome of *A. californica cana* individuals, we input the length in Mb (*x*) and solved for generations since introgression (*g*). Before visualization, we manually excluded two outlier ancestry segments that were <3bp long, which were likely spurious, and generated biologically implausible timing estimates.

### Quantifying inbreeding and isolation

Following the recommendations of Brault et al., (2026) for computing unbiased summary statistics comparable across studies, we used the depth-filtered, all-sites VCF file for each individual sample to estimate Pi on a per-sample basis (i.e., heterozygosity) using the program *pixy* v2.2.3 (Korunes & Samuk, 2021). We used default parameters, calculating summary statistics in 1 Mb sliding windows. For each individual, we excluded the reference genome scaffolds corresponding to the Z chromosome, the W chromosome, and the mitochondrial genome to avoid introducing biases from these haploid or hemizygous chromosomes. We then followed developer recommendations to calculate genome-wide genetic diversity by dividing the number of counted differences (i.e., heterozygous sites) by the number of remaining called sites.

To identify runs of homozygosity (ROH) in the genome of each sequenced individual, we used the depth-filtered all-sites VCF file for each sample as input for the *BCFtools* command ‘roh’, set the flags ‘-G30’ and ‘--AF-dflt 0.4’, following developer recommendations for calling ROH based on genotype data. Our depth of coverage (mean = 16.6x, range = 6.8x – 31.5x; Table 1) was sufficient to justify the direct use of genotypes rather than likelihoods (see Silva et al., 2024 for extensive investigation of the appropriate conditions for calling ROH). We then screened out the scaffolds corresponding to sex chromosomes and the mitochondrial genome and calculated fROH (proportion of the genome present in ROH) by dividing the summed length of ROH segments by the remaining length of the reference genome after screening.

Finally, we computed the number of private and diagnostic alleles present in each subspecies. To detect all variants, we re-filtered our all-sites VCF to include SNPs with 90% or greater completeness and a minimum minor allele count of 1. We then used this dataset (23 unique samples, 22,478,215 SNPs) to calculate the number of private (only occurring within a given subspecies) and diagnostic (private to a given subspecies and fixed within it) alleles present in each subspecies, using a custom R script.

### Quantifying the effect of introgression on isolation and adaptation

We then sought to uncover the evolutionary implications of introgressed *A. woodhouseii* ancestry within *A. californica cana*. To do this, we estimated fROH separately in regions of the genome where local ancestry was called as homozygous *A. californica*, homozygous *A. woodhouseii*, and heterozygous, for each *A. californica cana* individual. Additionally, we tested whether each ancestry class was significantly enriched for ROH in each sample by performing a two-sided permutation test where we randomized the location of each ROH across the genome 10,000 times, and then compared the observed fROH in each ancestry class to the null distribution. The *p*-value was calculated as the proportion of values in this null distribution that were as extreme or more extreme than our observed value, using a custom R script. We then repeated this two-sided permutation test approach, except we used the location of the *A. californica cana* diagnostic SNPs to assess whether these putatively adaptive alleles were primarily derived from, or masked by, interspecies introgression.

## Results

Using our filtered SNP dataset (23 samples, 9,419,028 SNPs, 2.44% missing genotypes) as input, we generated an unrooted phylogenetic network where the distance between two samples corresponds to their genetic distance (Fig. 1B). This network revealed two moderately diverged genetic clusters corresponding to *A. californica* and *A. woodhouseii*. Importantly, samples appear to cluster in the network according to taxonomy (e.g., species and subspecies rank) rather than technical variables (e.g., tissue type, sample age, etc.), confirming the success of our comprehensive bioinformatic investigation (Fig. S1-S8) in generating a robust SNP dataset that allows rigorous comparison among the mixture of modern and historical samples in our dataset. Of note, the branches leading to the three *A. californica cana* samples extend from the center of the network in between the two clusters, suggesting intermediate ancestry (Fig. 1B). Unsupervised ancestry assignment using our filtered, unlinked SNP dataset (23 samples, 201,511 SNPs and 2.76% missing genotypes) confirmed genomic admixture in all three *A. californica cana* samples, which were assigned between 66.8% - 85.1% *A. californica* ancestry and 14.9% - 33.1% *A. woodhouseii* ancestry (Fig. 1C). Separate analyses confirm that the close genealogical relationship between two of the *A. californica cana* individuals (Fig. S9) does not bias ancestry inference (Fig. S11). In all 23 samples, mitochondrial ancestry matches the ancestry present in the majority of the nuclear genome (Fig. 1C, S12).

After establishing that all three *A. californica cana* individuals from Eagle Mountain possess a mixture of *A. californica* and *A. woodhouseii* ancestry (Fig. 1), we wanted to understand the distribution of ancestry segments inherited from each parental species across the genome. To do so, we leveraged local ancestry inference which supported our genome-wide SNP-based analysis (Fig. 1C), and confirmed that nearly every chromosome in the genome contains introgressed ancestry segments from *A. woodhouseii* (Fig. 2). In our most admixed *A. californica cana* sample (MVZ 93535), a plurality of the genome is called as heterozygous (Fig. 2A). Based on the length of introgressed *A. woodhouseii* ancestry segments, we estimate that nearly all introgressed ancestry has been inherited on contemporary timescales (i.e., <1000 generations ago) in this Eagle Mountain population (median estimates 15.9–30.3 generations ago; Fig. 2). Meanwhile, very few segments were inherited on historical timescales (i.e., >1000 generations ago), across all three *A. californica cana* samples (Fig. 2).

**Figure 2.**
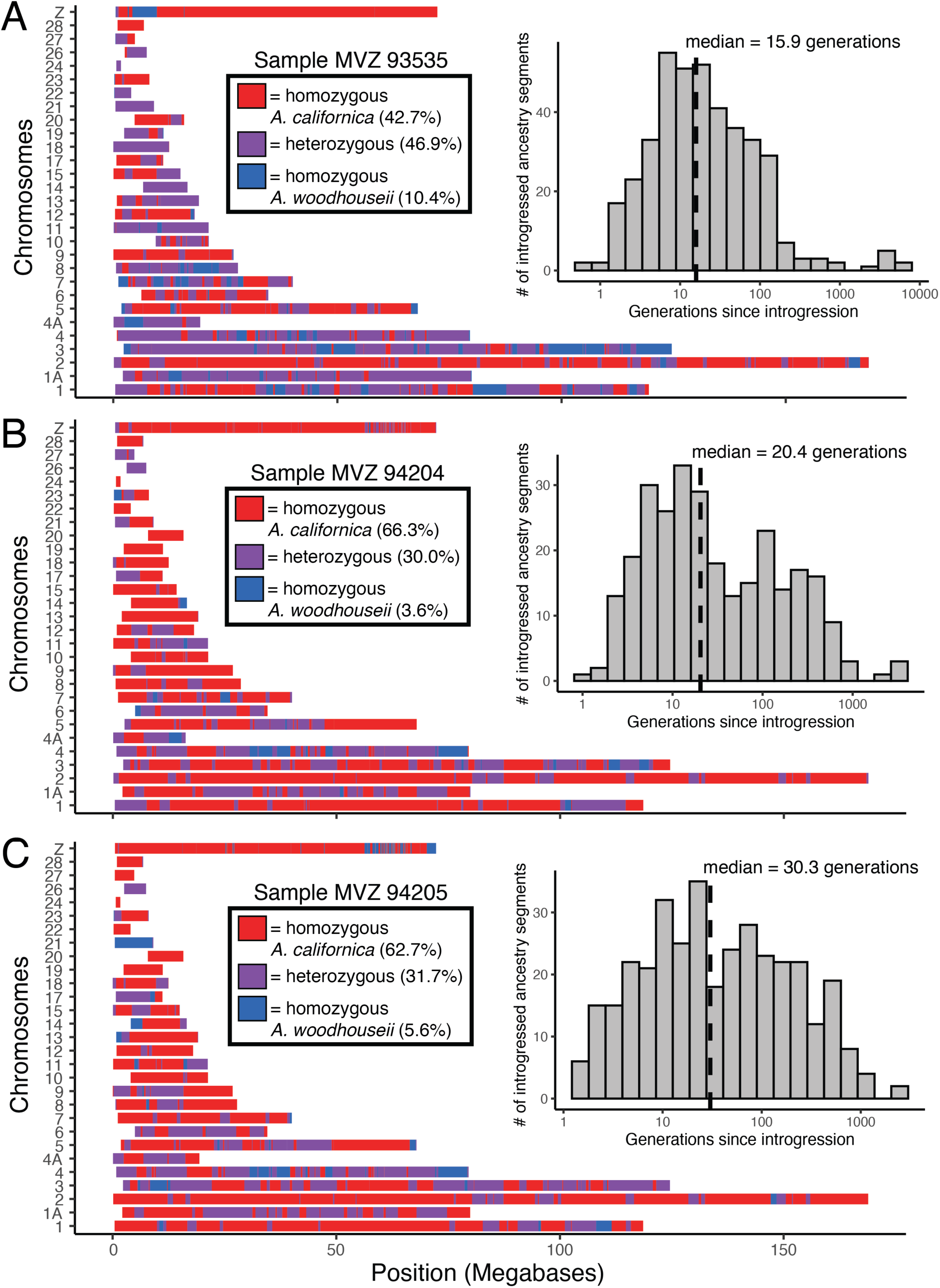
Bar charts representing each named chromosome in the reference genome. Bars are colored according to local ancestry inference for a given sample. Chromosomes appear unaligned because ancestry inference begins at the first ancestry informative marker on each chromosome, and ends at the last ancestry informative marker, without being extended to scaffold ends. The inset histogram in each panel shows the estimated number of generations since introgression for each of the *A. woodhouseii* ancestry segments identified in the genome of that individual.

To uncover the impacts of introgression in the genome of *A. californica cana*, we calculated metrics of genetic diversity and uniqueness on a per-subspecies basis. These metrics include heterozygosity and runs of homozygosity (ROH), which reflect population size and degree of inbreeding. Additionally, we calculated numbers of private and diagnostic alleles, which reflect population isolation and differentiation (Fig. 3). Overall, *A. californica cana* individuals display relatively low genetic diversity (Fig. 3A) and a relatively high proportion of the genome present in ROH (fROH) compared with other *A. californica* subspecies (Fig. 3B), suggesting reduced population size and a moderately increased level of inbreeding. Additionally, *A. californica cana* displays a moderately elevated number of diagnostic and private alleles, suggesting increased genetic drift in geographic isolation relative to other *A. californica* populations. Of note, *A. californica hypoleuca* from Baja California Sur displays elevated fROH and an elevated number of diagnostic alleles, suggesting strong isolation, although these results ought to be interpreted cautiously in light of the small sample size (n=1) for this subspecies.

**Figure 3.**
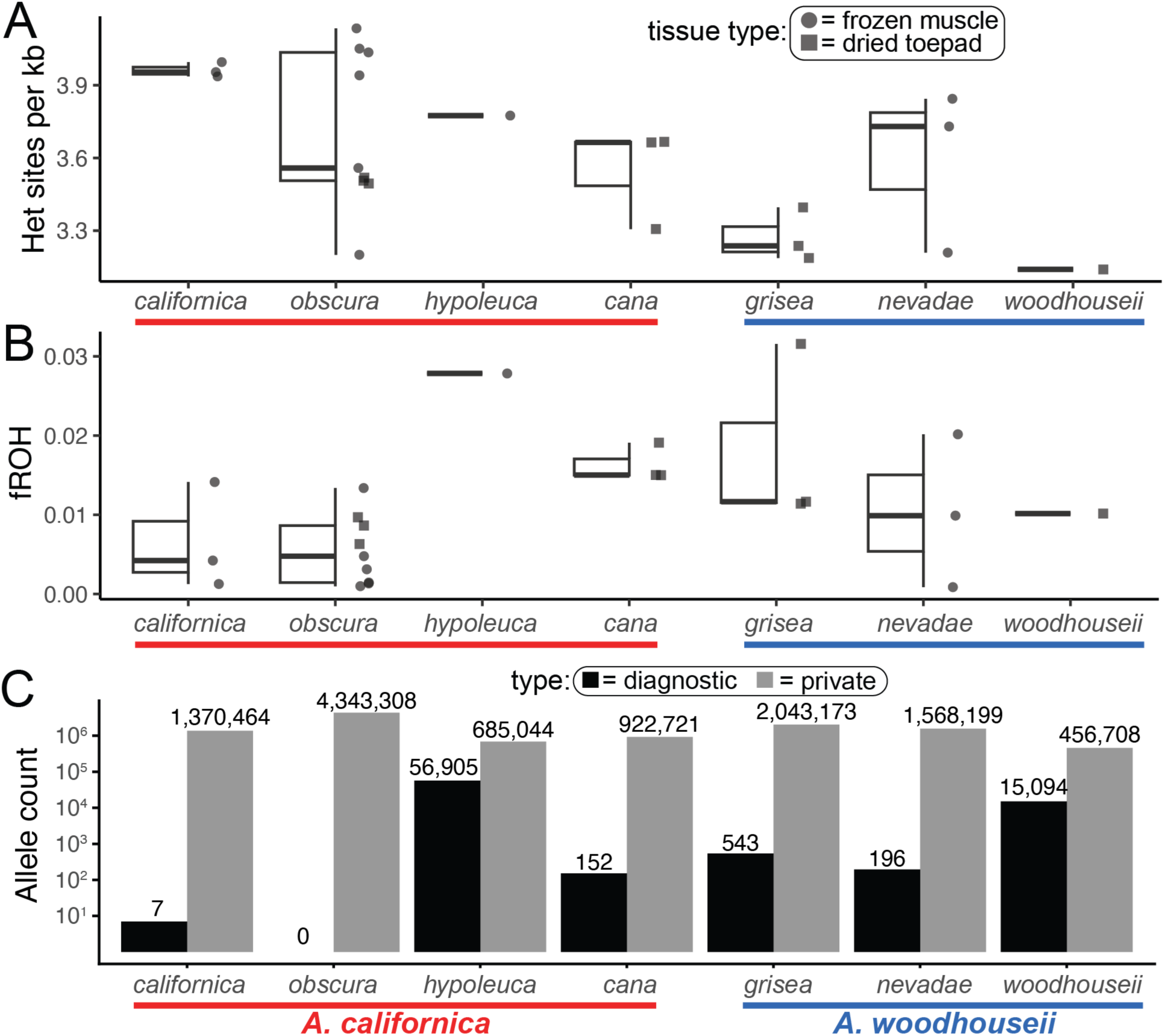
Quantifying inbreeding and isolation. **A)** Boxplot showing the average number of heterozygous sites per 1000 called genotypes across all nuclear scaffolds. Each dot corresponds to the average value for a single individual, and the shape of that dot corresponds to tissue type (dried toepad versus frozen muscle). **B)** Boxplot showing the total proportion of the nuclear genome spanned by runs of homozygosity (fROH). **C)** Barplot showing the number of diagnostic (black) and private (gray) alleles present in each subspecies.

If gene flow occurs after inbreeding, introgressed ancestry can mask ROH and therefore the deleterious effects of inbreeding and isolation, e.g., in cases of ‘genetic rescue’ (Tallmon et al., 2004; Whiteley et al., 2015). Here we tested whether introgression of *A. woodhouseii* ancestry segments into the geographically isolated *A. californica cana* population on Eagle Mountain could serve this purpose, acting as a case of natural genetic rescue. To do this, we first compared the timing of inbreeding versus the timing of introgression, using the size of ROH segments versus the size of introgressed *A. woodhouseii* ancestry segments to compute our estimates (Fig. 4A). In each *A. californica cana* individual, we found no significant difference in the timing of inbreeding versus introgression, suggesting that these processes occurred contemporaneously. As expected, if these processes occurred contemporaneously, we found mixed evidence for masking of ROH by introgressed *A. woodhouseii* ancestry segments (Fig. 4B). Specifically, we found that fROH was depleted below expected levels in regions of heterozygous ancestry (significantly depleted in 2/3 individuals), suggesting that introgression of *A. woodhouseii* ancestry initially masks signatures of inbreeding. Yet, we found that in regions homozygous for *A. woodhouseii* ancestry, fROH is roughly equal to or even greater than the null expectation (significant in 1/3 individuals; Fig. 4B). This suggests that when inbreeding follows introgression, introgressed *A. woodhouseii* ancestry segments can contribute to fROH, and the initial masking role of these introgressed ancestry segments is lost.

**Figure 4.**
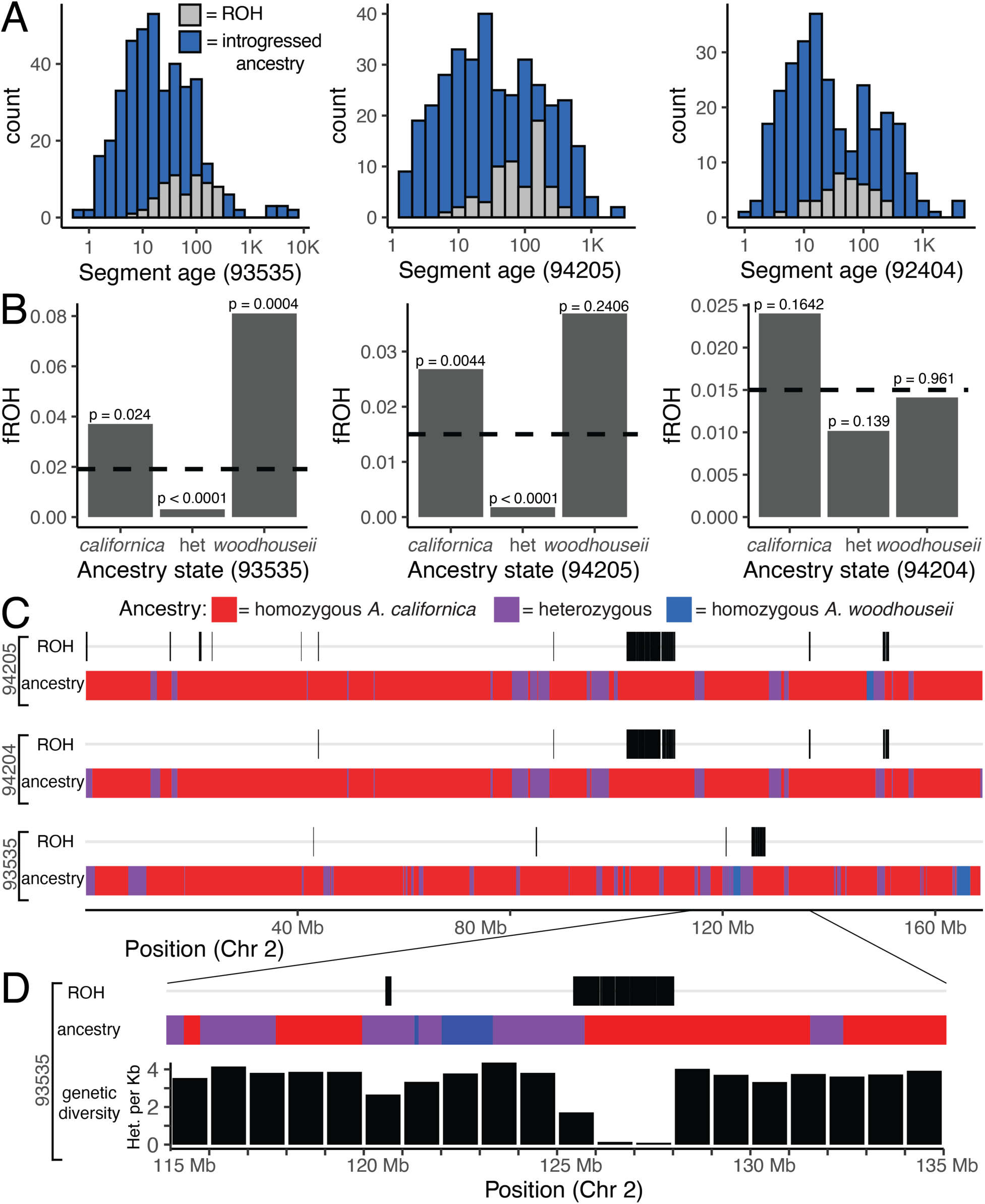
Investigating the interplay between the opposing forces of inbreeding and introgression. **A)** Histograms comparing the estimated age (units = generations ago) of genomic segments derived from inbreeding (gray) and interspecies introgression (blue) in each of the three *A. californica cana* individuals sampled from Eagle Mountain. **B)** Bar charts showing the proportion of each ancestry class present in runs of homozygosity (fROH). The dashed line in each panel represents expected fROH in each ancestry class, given the null hypothesis that ROH segments are distributed randomly across the genome. The p-value above each bar was generated based on a two-sided permutation test and represents the probability of observing a value as or more extreme than the observed, given this null hypothesis is true. **C)** Plots visualizing ROH (top) and ancestry (bottom) across chromosome 2. In each plot, a thin gray line indicates a non-ROH region, while a black box indicates a called ROH. **D)** A zoomed in view of a putative example of introgression of *A. woodhouseii* haplotypes partially masking a large ROH in sample MVZ 93535.

To illustrate this complex scenario of contemporaneous inbreeding and introgression, we co-plotted ancestry segments and ROH segments across Chromosome 2, the largest chromosome in our reference genome, in all three sequenced *A. californica cana* individuals (Fig. 4C). This visualization reveals that ROH on this chromosome are found almost exclusively in regions called as homozygous for *A. californica* ancestry. A zoomed in view (Fig. 4D) reveals a putative case of introgressed *A. woodhouseii* ancestry (spanning ∼120 Mb – ∼125 Mb) partially masking a ROH (spanning ∼125 Mb – ∼127 Mb) in sample MVZ 93535. Overall, this genomic evidence paints a complex picture of contemporaneous inbreeding and introgression, with partial masking of ROH by introgressed *A. woodhouseii* ancestry segments in the *A. californica cana* population on Eagle Mountain.

## Discussion

Cases of shared phenotypic traits between geographically isolated populations inhabiting similar conditions have been classically considered as examples of convergent evolution (Losos, 2011). Yet, the genomic revolution in evolutionary biology continues to reveal how complex and unexpected evolutionary mechanisms can generate similar genomic and phenotypic patterns (Allard & Kumar, 2026). Here, we use museum genomics to investigate an apparent case of convergent evolution between California Scrub-Jay (*Aphelocoma californica*) populations on the western edge of the Mojave Desert and Woodhouse’s Scrub-jay (*A. woodhouseii*) populations on the eastern edge of the Mojave, that share a suite of phenotypic traits (Pitelka, 1951). Our results refute the long-held notion that *A. californica cana* represents an evolutionarily unique, locally adapted form of *A. californica* (Pitelka, 1951). Instead, we demonstrate that *A. californica cana* represents a group of hybrids united by shared phenotypic intermediacy between *A. californica* and *A. woodhouseii*. Herein, we contextualize our results alongside other examples of the importance of the Mojave Desert as a biogeographic barrier in shaping the biodiversity of southwestern North America. Further, we discuss what these results can contribute to the broader discussion in population genetics regarding how the counteracting forces of gene flow (i.e., outbreeding) and inbreeding interact to shape the long-term fitness of small, peripheral isolate populations. Finally, we detail the implications of these findings for understanding the taxonomy of the scrub-jay clade, and for guiding effective conservation management strategies in this group.

### Revealing the timing and dynamics of ancestry sharing across the Mojave Desert

Recent genomic work has demonstrated that the size and distribution of introgressed ancestry in the genomes of hybrid individuals can be used to reconstruct the timing and dynamics of hybridization (Blain et al., 2025; Langdon et al., 2024; Robles et al., 2025; Schumer et al., 2020). Here, we used local ancestry inference to reveal that minor parent ancestry tracts (i.e., heterozygous or homozygous *A. woodhouseii*) make up a sizable portion (33.6–57.3%; Fig. 2) of the genomes of *A. californica cana* individuals sampled from Eagle Mountain. These genomic data confirm previous evidence from microsatellites and mitochondrial DNA (Gowen et al., 2014) and phenotypic data (Peterson, 1991), suggesting east to west movement of *A. woodhouseii* individuals into the eastern edge of the range of *A. californica*. In the hybrid individuals we sequenced from Eagle Mountain, the size distribution of minor parent ancestry tracts suggests hybridization on contemporary timescales, with the majority of detectable introgression dating back to hybridization events occurring 10–100 generations before these three individuals were sampled in 1945.

Importantly, this estimated timing of hybridization refutes the notion that intermediacy results from residual ancestry left over from periods of habitat connectivity during Pleistocene glacial cycles (Cicero, 1996; Peterson, 1991). If population connectivity in the scrub-jays was mainly facilitated by the emergence of continuous coniferous woodland habitat across the Mojave Desert (Wells & Berger, 1967), we would expect the majority of introgressed ancestry in the individuals we sequenced to date 10K–40K generations ago (based on an estimated generation time of one year). Instead, we find support for contemporary migration between *A. californica* and *A. woodhouseii*, with nearly all introgressed ancestry dating to <1K generations ago. These results are in line with morphological evidence from museum specimens, which suggest directionally biased dispersal of *A. woodhouseii* across the Mojave Desert, into the distribution of *A. californica* on contemporary timescales (0.34–1.25% of *A. californica* specimens identified as immigrants or intergrades; Peterson, 1991). Ecological studies have consistently found that scrub-jay dispersal is female-biased in both *A. coerulescens* (Aguillon et al., 2017; Coulon et al., 2010; Driscoll et al., 2024) and *A. insularis* (Langin et al., 2015), suggesting that female *A. woodhouseii* individuals could be more likely to disperse across the Mojave and reach Eagle Mountain. Still, we found no *A. woodhouseii* mitochondrial hapolotypes among the three sequenced specimens from Eagle Mountain, which suggests successful purging of minor parent (*A. woodhouseii*) mitochondrial ancestry in this population, as has been demonstrated repeatedly in other hybrid swarms (e.g., in *Xiphophorus* swordtail fish; Moran et al., 2024). Overall, these results shed new light on both the timing and the dynamics of introgression across the Mojave Desert, and highlight the important role of deserts as filter barriers structuring the avian biodiversity of the southwestern United States and northern Mexico (Provost et al., 2018, 2021).

### The fitness consequences of hybridization

Population genetic theory suggests that small peripheral isolate populations can fall into extinction vortices, brought on by the compounding effects of extreme genetic drift, reduced efficacy of natural selection, and increased inbreeding, all of which are inherent to small populations (Fagan & Holmes, 2006; Gilpin & Soulé, 1986). Therefore, dispersal from the core of the species’ distribution into these peripheral isolate populations is often essential for maintaining genetic diversity (see Nguyen et al., 2026 for an example of this in *A. coerulescens*) and preventing the accumulation of runs of homozygosity (ROH) and their corresponding negative fitness consequences (Kyriazis et al., 2025). Here, we demonstrate that regions of heterozygous ancestry are depleted of ROH (significant in two out of three hybrid individuals; Fig. 4), confirming that, initially, *A. woodhouseii* ancestry masks signatures of inbreeding in the *A. californica cana* population on Eagle Mountain. Yet, elevated fROH in homozygous *A. woodhouseii* ancestry segments (significant in 1/3 individuals) suggests that when inbreeding occurs after introgression, this initial masking effect disappears. Therefore, when inbreeding follows introgression, any potential fitness benefits of the initial introgression event are likely to disappear, or even reverse, if introgressed ancestry carries a large load of recessive deleterious mutations (i.e., outbreeding depression; Edmands & Timmerman, 2003; Frankham et al., 2011). Overall, depletion of ROH within regions of heterozygous ancestry suggests that introgression prevents genetic erosion and moderates the effects of consanguineous mating within the small, isolated *A. californica cana* population on Eagle Mountain. Further study of this natural example of ‘genetic rescue’ will be needed to better understand the evolutionary trade-offs associated with interspecies introgression in peripheral isolate populations.

### Taxonomic and conservation implications

While many take issue with the taxonomic rank of subspecies (De Queiroz, 2020), and some even argue that subspecies do not correspond to real ontological entities and therefore should not be used in new taxonomies (Burbrink et al., 2022), even skeptics agree that historically described subspecies provide valuable fodder as taxonomic hypotheses to be tested with modern methodologies. Here we use museum genomics to demonstrate that the long-recognized subspecies of California Scrub-jay, *A. californica cana*, is actually a small collection of hybrid individuals, not a single evolutionary lineage descended from a common ancestor. Therefore, *A. californica cana* does not represent a valid subspecies by any commonly held conception of the rank (e.g., De Queiroz, 2020; Winker, 2010). Instead, the *A. californica cana* population on Eagle Mountain would be more accurately described as a hybrid swarm, i.e., an isolated population where all sampled individuals possess admixed ancestry (Campbell et al., 2024), albeit a very small one. Hybrid swarms have been described regularly in plants, where behavioral mate choice barriers cannot prevent hybridization between nearby individuals (Oka & Chang, 1961; Yan et al., 2017). Yet in birds, hybrid swarms are not commonly found or recognized. One example that provides perhaps the closest parallel to the hybrid swarm we have identified here is the subspecies of Spotted Towhee, *Pipilo maculatus macronyx*, which shares both phenotypic traits and genomic ancestry with the Collared Towhee (*Pipilo ocai*; DeRaad et al., 2023; Kingston et al., 2014; Sibley, 1954). Here, we refute the validity of the longstanding subspecies *A. californica cana* and suggest that it be synonymized with the geographically proximate subspecies *A. c. obscura*. Although we have refuted the validity of *A. californica cana* as a distinct subspecies, disjunct peripheral isolate populations of California Scrub-jay are still worth conserving. Moreover, our data suggest that habitat protection and restoration of the oak woodlands along the west coast of the United States and Mexico is the most relevant way to preserve genetic diversity and connectivity, and therefore the long-term health, of the California Scrub-jay.

## Conclusions

The ubiquitous role that interspecies gene flow and introgression play in shaping patterns of global biodiversity continues to be revealed in greater detail as we generate genomic data from increasingly rare and understudied taxa (e.g., DeBaun et al., 2023; Everson et al., 2020; Linck et al., 2020; Wood et al., 2023). Here, we have demonstrated that a classic example of convergent evolution in the long-recognized subspecies *A. californica cana* is instead a case of cryptic gene flow on contemporary timescales. Further, we provide an empirical demonstration that interspecies gene flow can mask signatures of inbreeding in the genome of small peripheral isolate populations, potentially providing short-term fitness benefits (a la traditional intraspecies genetic rescue; Whiteley et al., 2015). Still, we find that introgressed ancestry segments can contribute to fROH when introgression precedes inbreeding, suggesting that ongoing migration into small populations is necessary to maintain the beneficial masking effects of genetic rescue over evolutionary timescales (e.g., Aguilar-Gómez et al., 2025; Nguyen et al., 2026). Overall, this project provides a model for incorporating historical museum specimens alongside fresh tissue samples into phylogeographic and population genetic studies (Potter et al., 2024; Sharo et al., 2025; Tims et al., 2024), provided that careful attention is given to both molecular and bioinformatic processing. This advance opens a myriad of new possibilities for understanding the evolutionary mechanisms driving phenotypic and genomic patterns in rare and range-restricted taxa across the globe.

## Acknowledgments

This work was supported by the California Conservation Genomics Project, with funding provided to the University of California by the State of California, State Budget Act of 2019 (UC Award ID RSI-19-690224). Genomic sequencing was partially supported by funds from the National Science Foundation (DEB-1652979). We thank the Museum of Vertebrate Zoology (MVZ) at the University of California, Berkeley, the Field Museum of Natural History (FMNH), and the Moore Laboratory of Zoology (MLZ) for providing the tissue loans needed to complete this project. DAD was supported by a La Kretz Center for California Conservation Science Postdoctoral Fellowship. This work used computational and storage services associated with the Hoffman2 Cluster which is operated by the UCLA Office of Advanced Research Computing’s Research Technology Group.

## Conflicts of Interest

The authors declare no conflicts of interest.

## Ethics Statement

No live animals were handled as part of this study. All subsampling of museum specimens and frozen tissue samples followed IACUC guidelines for the given institution.

## Author Contributions

Devon A. DeRaad: designed research; performed research; analyzed data; writing – original draft. Margaret E. Schedl: laboratory analysis; writing – review and editing. Alana K. Pizarro: laboratory analysis; writing – review and editing. John E. McCormack: secured funding; writing – review and editing; supervision. Rauri C. K. Bowie: writing – review and editing. Carla Cicero: designed research; writing – review and editing. A. Townsend Peterson: designed research; writing – review and editing. Stepfanie M. Aguillón: secured funding; writing – review and editing; supervision.

## Data accessibility

All code necessary to reproduce the results presented here can be viewed at: github.com/DevonDeRaad/eagle.mountain. The raw whole genome sequence data (.fastq format) generated here for 23 unique *Aphelocoma* samples will be permanently accessioned via NCBI’s Sequence Read Archive (SRA) upon manuscript acceptance.

## Benefit-Sharing

The benefits from this research include the public distribution of all molecular laboratory and bioinformatic protocols used in this research via the public GitHub repository: github.com/DevonDeRaad/eagle.mountain, and the public distribution of all genomic sequence data generated herein, via the NCBI web portal.

## Notes

https://github.com/DevonDeRaad/eagle.mountain

### Competing Interest Statement

The authors have declared no competing interest.

## References

Aguilar-Gómez, D., Yuan, L., Zhang, Y., Ochoa, A., Culver, M., Fitak, R. R., Onorato, D., Lohmueller, K. E., & Nielsen, R. (2025). Genetic rescue of Florida panthers reduced homozygosity but did not swamp ancestral genotypes. Proceedings of the National Academy of Sciences, 122(31), e2410945122. 10.1073/pnas.2410945122

Aguillon, S. M., Fitzpatrick, J. W., Bowman, R., Schoech, S. J., Clark, A. G., Coop, G., & Chen, N. (2017). Deconstructing isolation-by-distance: The genomic consequences of limited dispersal. PLOS Genetics, 13(8), e1006911. 10.1371/journal.pgen.1006911

Alexander, D. H., Novembre, J., & Lange, K. (2009). Fast model-based estimation of ancestry in unrelated individuals. Genome Research, 19(9), 1655–1664. 10.1101/gr.094052.109

Allard, J. B., & Kumar, S. (2026). The genetic foundations of convergent traits. Nature Reviews Genetics, 27(7), 563–578. 10.1038/s41576-026-00933-7

Avise, J. C., & Robinson, T. J. (2008). Hemiplasy: A New Term in the Lexicon of Phylogenetics. Systematic Biology, 57(3), 503–507. 10.1080/10635150802164587

Benham, P. M., & Bowie, R. C. K. (2023). Natural history collections as a resource for conservation genomics: Understanding the past to preserve the future. Journal of Heredity, 114(4), 367–384. 10.1093/jhered/esac066

Billerman, S. M., & Walsh, J. (2019). Historical DNA as a tool to address key questions in avian biology and evolution: A review of methods, challenges, applications, and future directions. Molecular Ecology Resources, 19(5), 1115–1130. 10.1111/1755-0998.13066

Blain, S. A., Justen, H. C., Langdon, Q. K., & Delmore, K. E. (2025). Repeatable Selection on Large Ancestry Blocks in an Avian Hybrid Zone. Molecular Biology and Evolution, 42(3), msaf044. 10.1093/molbev/msaf044

Boakes, E. H., McGowan, P. J. K., Fuller, R. A., Chang-qing, D., Clark, N. E., O’Connor, K., & Mace, G. M. (2010). Distorted Views of Biodiversity: Spatial and Temporal Bias in Species Occurrence Data. PLOS Biology, 8(6), e1000385. 10.1371/journal.pbio.1000385

Bolnick, D. I., Barrett, R. D. H., Oke, K. B., Rennison, D. J., & Stuart, Y. E. (2018). (Non)Parallel Evolution. Annual Review of Ecology, Evolution, and Systematics, 49, 303–330. 10.1146/annurev-ecolsys-110617-062240

Botero-Castro, F., & Wolf, J. B. W. (2026). Determinants of mutation load in birds. Genetics, 232(4), iyag033. 10.1093/genetics/iyag033

Brault, M., Brazier, T., Mackintosh, A., Paupe, A., Lascoux, M., & Glémin, S. (2026). A Recipe for a Good π. How to Properly Estimate Population Genetics Summary Statistics and Why we Should Systematically Report Them. Genome Biology and Evolution, 18(6), evag103. 10.1093/gbe/evag103

Broad Institute. (2019). Picard Toolkit [Computer software]. Broad Institute, GitHub repository. https://broadinstitute.github.io/picard/

Bruxaux, J., Gabrielli, M., Ashari, H., Prŷs-Jones, R., Joseph, L., Milá, B., Besnard, G., & Thébaud, C. (2018). Recovering the evolutionary history of crowned pigeons (Columbidae: Goura): Implications for the biogeography and conservation of New Guinean lowland birds. Molecular Phylogenetics and Evolution, 120, 248–258. 10.1016/j.ympev.2017.11.022

Burbrink, F. T., Crother, B. I., Murray, C. M., Smith, B. T., Ruane, S., Myers, E. A., & Pyron, R. A. (2022). Empirical and philosophical problems with the subspecies rank. Ecology and Evolution, 12(7), e9069. 10.1002/ece3.9069

Campbell, J. N., Mandeville, E. G., Lewis, N. C., & Meuser, A. V. (2024). The ambiguity of “hybrid swarm”: Inconsistent definitions and applications in existing research (p. 2024.10.11.617831). bioRxiv. 10.1101/2024.10.11.617831

Chang, C. C., Chow, C. C., Tellier, L. C., Vattikuti, S., Purcell, S. M., & Lee, J. J. (2015). Second-generation PLINK: Rising to the challenge of larger and richer datasets. GigaScience, 4(1), s13742–015-0047–0048. 10.1186/s13742-015-0047-8

Cheek, R. G., Forester, B. R., Salerno, P. E., Trumbo, D. R., Langin, K. M., Chen, N., Scott Sillett, T., Morrison, S. A., Ghalambor, C. K., & Chris Funk, W. (2022). Habitat-linked genetic variation supports microgeographic adaptive divergence in an island-endemic bird species. Molecular Ecology, 31(10), 2830–2846. 10.1111/mec.16438

Cheek, R. G., Hohenlohe, P. A., Sillett, T. S., Morrison, S. A., Funk, W. C., & Ghalambor, C. K. (2026). Genetic parallelism underlying repeated bill divergence in the island scrub-jay (Aphelocoma insularis) increases at higher genetic levels of organization. Evolution, 80(2), 381–395. 10.1093/evolut/qpaf235

Chen, N., Cosgrove, E. J., Bowman, R., Fitzpatrick, J. W., & Clark, A. G. (2016). Genomic Consequences of Population Decline in the Endangered Florida Scrub-Jay. Current Biology, 26(21), 2974–2979. 10.1016/j.cub.2016.08.062

Chen, S., Zhou, Y., Chen, Y., & Gu, J. (2018). fastp: An ultra-fast all-in-one FASTQ preprocessor. Bioinformatics, 34(17), i884–i890. 10.1093/bioinformatics/bty560

Cicero, C. (1996). Sibling Species of Titmice in the Parus Inornatus Complex (Aves: Paridae). Univ of California Press.

Corbett-Detig, R., & Nielsen, R. (2017). A Hidden Markov Model Approach for Simultaneously Estimating Local Ancestry and Admixture Time Using Next Generation Sequence Data in Samples of Arbitrary Ploidy. PLOS Genetics, 13(1), e1006529. 10.1371/journal.pgen.1006529

Coulon, A., Fitzpatrick, J. W., Bowman, R., & Lovette, I. J. (2010). Effects of Habitat Fragmentation on Effective Dispersal of Florida Scrub-Jays. Conservation Biology, 24(4), 1080–1088. 10.1111/j.1523-1739.2009.01438.x

Curry, R. L., Peterson, A. T., Langen, T. A., Pyle, P., & Patten, M. A. (2020). Woodhouse’s Scrub-Jay (Aphelocoma woodhouseii), version 1.0. In Birds of the World (P. G. Rodewald, Editor). Cornell Lab of Ornithology. 10.2173/bow.wooscj2.01

Curry, R. L., Peterson, A. T., Langen, T. A., Pyle, P., & Patten, M. A. (2024). California Scrub-Jay (Aphelocoma californica), version 1.1. In Birds of the World (P. G. Rodewald and S. M. Billerman, Editors). Cornell Lab of Ornithology. 10.2173/bow.cowscj1.01.1

Curti, J., MacDonald, Z., Benham, P., Bowie, R., Delaney, K., Harrigan, R., Lohmueller, K., Riley, S., Shultz, A., Wayne, R., & Shaffer, H. B. (2025). Why didn’t the quail cross the road? Using whole-genome data to evaluate roadways as barriers to gene flow in a North American ground-dwelling bird. Authorea. 10.22541/au.174387447.73877055/v1

Danecek, P., Auton, A., Abecasis, G., Albers, C. A., Banks, E., DePristo, M. A., Handsaker, R. E., Lunter, G., Marth, G. T., Sherry, S. T., McVean, G., & Durbin, R. (2011). The variant call format and VCFtools. Bioinformatics, 27(15), 2156–2158. 10.1093/bioinformatics/btr330

Danecek, P., Bonfield, J. K., Liddle, J., Marshall, J., Ohan, V., Pollard, M. O., Whitwham, A., Keane, T., McCarthy, S. A., Davies, R. M., & Li, H. (2021). Twelve years of SAMtools and BCFtools. GigaScience, 10(2). 10.1093/gigascience/giab008

De Queiroz, K. (2020). An Updated Concept of Subspecies Resolves a Dispute about the Taxonomy of Incompletely Separated Lineages. Herpetological Review, 51(3), 459–461.

DeBaun, D., Rabibisoa, N., Raselimanana, A. P., Raxworthy, C. J., & Burbrink, F. T. (2023). Widespread reticulate evolution in an adaptive radiation. Evolution, 77(4), 931–945. 10.1093/evolut/qpad011

DeRaad, D. A. (2022). SNPfiltR: An R package for interactive and reproducible SNP filtering. Molecular Ecology Resources, 22(6), 2443–2453. 10.1111/1755-0998.13618

DeRaad, D. A., Applewhite, E. E., Tsai, W. L. E., Terrill, R. S., Kingston, S. E., Braun, M. J., & McCormack, J. E. (2023). Hybrid zone or hybrid lineage: A genomic reevaluation of Sibley’s classic species conundrum in Pipilo towhees. Evolution, 77(3), 852–869. 10.1093/evolut/qpac068

DeRaad, D. A., Escalona, M., Benham, P. M., Marimuthu, M. P. A., Sahasrabudhe, R. M., Nguyen, O., Chumchim, N., Beraut, E., Fairbairn, C. W., Seligmann, W., Bowie, R. C. K., Cicero, C., McCormack, J. E., & Wayne, R. K. (2023). De novo assembly of a chromosome-level reference genome for the California Scrub-Jay, *Aphelocoma californica*. Journal of Heredity, 114(6), 669–680. 10.1093/jhered/esad047

DeRaad, D. A., McCormack, J. E., Chen, N., Peterson, A. T., & Moyle, R. G. (2022). Combining Species Delimitation, Species Trees, and Tests for Gene Flow Clarifies Complex Speciation in Scrub-Jays. Systematic Biology, 71(6), 1453–1470. 10.1093/sysbio/syac034

Driscoll, R. M. H., Beaudry, F. E. G., Cosgrove, E. J., Bowman, R., Fitzpatrick, J. W., Schoech, S. J., & Chen, N. (2024). Allele frequency dynamics under sex-biased demography and sex-specific inheritance in a pedigreed jay population. Genetics, 227(3), iyae075. 10.1093/genetics/iyae075

Edelman, N. B., Frandsen, P. B., Miyagi, M., Clavijo, B., Davey, J., Dikow, R. B., García-Accinelli, G., Van Belleghem, S. M., Patterson, N., Neafsey, D. E., Challis, R., Kumar, S., Moreira, G. R. P., Salazar, C., Chouteau, M., Counterman, B. A., Papa, R., Blaxter, M., Reed, R. D., … Mallet, J. (2019). Genomic architecture and introgression shape a butterfly radiation. Science, 366(6465), 594–599. 10.1126/science.aaw2090

Edmands, S., & Timmerman, C. C. (2003). Modeling Factors Affecting the Severity of Outbreeding Depression. Conservation Biology, 17(3), 883–892. 10.1046/j.1523-1739.2003.02026.x

Edwards, S. V., Fang, B., Khost, D., Kolyfetis, G. E., Cheek, R. G., DeRaad, D. A., Chen, N., Fitzpatrick, J. W., McCormack, J. E., Funk, W. C., Ghalambor, C. K., Garrison, E., Guarracino, A., Li, H., & Sackton, T. B. (2025). Multispecies pangenomes reveal a pervasive influence of population size on structural variation. Science, 390(6778), eadw1931. 10.1126/science.adw1931

Everson, K. M., Goodman, S. M., & Olson, L. E. (2020). Speciation and gene flow in two sympatric small mammals from Madagascar, Microgale fotsifotsy and M. soricoides (Mammalia: Tenrecidae). Molecular Ecology, 29(9), 1717–1729. 10.1111/mec.15433

Fagan, W. F., & Holmes, E. E. (2006). Quantifying the extinction vortex. Ecology Letters, 9(1), 51–60. 10.1111/j.1461-0248.2005.00845.x

Frankham, R., Ballou, J. D., Eldridge, M. D. B., Lacy, R. C., Ralls, K., Dudash, M. R., & Fenster, C. B. (2011). Predicting the Probability of Outbreeding Depression. Conservation Biology, 25(3), 465–475. 10.1111/j.1523-1739.2011.01662.x

Gilpin, M. E., & Soulé, E. M. (1986). Minimum viable populations: Processes of species extinction. Conservation Biology: The Science of Scarcity and Diversity. Sinauer Associates. https://cir.nii.ac.jp/crid/1570572700611516416

Ginolhac, A., Rasmussen, M., Gilbert, M. T. P., Willerslev, E., & Orlando, L. (2011). mapDamage: Testing for damage patterns in ancient DNA sequences. Bioinformatics, 27(15), 2153–2155. 10.1093/bioinformatics/btr347

Gowen, F. C., Maley, J. M., Cicero, C., Peterson, A. T., Faircloth, B. C., Warr, T. C., & McCormack, J. E. (2014). Speciation in Western Scrub-Jays, Haldane’s rule, and genetic clines in secondary contact. BMC Evolutionary Biology, 14, 135. 10.1186/1471-2148-14-135

Hibbins, M. S., Gibson, M. J., & Hahn, M. W. (2020). Determining the probability of hemiplasy in the presence of incomplete lineage sorting and introgression. eLife, 9, e63753. 10.7554/eLife.63753

Huson, D. H., & Bryant, D. (2006). Application of phylogenetic networks in evolutionary studies. Molecular Biology and Evolution, 23(2), 254–267. 10.1093/molbev/msj030

Jiang, Z., Cheng, Y., Zhang, S., Zang, W., He, P., Zhang, D., Mei, J., Cui, P., Qu, Y., & Wu, H. (2025). Museomics Deciphers the Phylogeographic Differentiation and Conservation Status of a Montane Pheasant. Integrative Zoology, 0, 1–14. 10.1111/1749-4877.70020

Jónsson, H., Ginolhac, A., Schubert, M., Johnson, P. L. F., & Orlando, L. (2013). mapDamage2.0: Fast approximate Bayesian estimates of ancient DNA damage parameters. Bioinformatics, 29(13), 1682–1684. 10.1093/bioinformatics/btt193

Kingston, S. E., Navarro-Sigüenza, A. G., García-Trejo, E. A., Vázquez-Miranda, H., Fagan, W. F., & Braun, M. J. (2014). Genetic differentiation and habitat connectivity across towhee hybrid zones in Mexico. Evolutionary Ecology, 28(2), 277–297. 10.1007/s10682-013-9673-8

Korunes, K. L., & Samuk, K. (2021). pixy: Unbiased estimation of nucleotide diversity and divergence in the presence of missing data. Molecular Ecology Resources, 21(4), 1359–1368. 10.1111/1755-0998.13326

Kyriazis, C. C., Robinson, J. A., & Lohmueller, K. E. (2025). Long runs of homozygosity are reliable genomic markers of inbreeding depression. Trends in Ecology & Evolution, 40(9), 874–884. 10.1016/j.tree.2025.06.013

Langdon, Q. K., Groh, J. S., Aguillon, S. M., Powell, D. L., Gunn, T., Payne, C., Baczenas, J. J., Donny, A., Dodge, T. O., Du, K., Schartl, M., Ríos-Cárdenas, O., Gutiérrez-Rodríguez, C., Morris, M., & Schumer, M. (2024). Swordtail fish hybrids reveal that genome evolution is surprisingly predictable after initial hybridization. PLOS Biology, 22(8), e3002742. 10.1371/journal.pbio.3002742

Langin, K. M., Sillett, T. S., Funk, W. C., Morrison, S. A., Desrosiers, M. A., & Ghalambor, C. K. (2015). Islands within an island: Repeated adaptive divergence in a single population. Evolution, 69(3), 653–665. 10.1111/evo.12610

Langmead, B., & Salzberg, S. L. (2012). Fast gapped-read alignment with Bowtie 2. Nature Methods, 9(4), 357–359. 10.1038/nmeth.1923

Li, H., & Durbin, R. (2009). Fast and accurate short read alignment with Burrows-Wheeler transform. Bioinformatics (Oxford, England), 25(14), 1754–1760. 10.1093/bioinformatics/btp324

Li, H., Handsaker, B., Wysoker, A., Fennell, T., Ruan, J., Homer, N., Marth, G., Abecasis, G., Durbin, R., & 1000 Genome Project Data Processing Subgroup. (2009). The Sequence Alignment/Map format and SAMtools. Bioinformatics, 25(16), 2078–2079. 10.1093/bioinformatics/btp352

Linck, E. B., & Cadena, C. D. (2025). A Latitudinal Gradient of Reference Genomes. Molecular Ecology, 34(23), e17551. 10.1111/mec.17551

Linck, E., Freeman, B. G., & Dumbacher, J. P. (2020). Speciation and gene flow across an elevational gradient in New Guinea kingfishers. Journal of Evolutionary Biology, 33(11), 1643–1652. 10.1111/jeb.13698

Losos, J. B. (2011). CONVERGENCE, ADAPTATION, AND CONSTRAINT. Evolution, 65(7), 1827–1840. 10.1111/j.1558-5646.2011.01289.x

Manichaikul, A., Mychaleckyj, J. C., Rich, S. S., Daly, K., Sale, M., & Chen, W.-M. (2010). Robust relationship inference in genome-wide association studies. Bioinformatics, 26(22), 2867–2873. 10.1093/bioinformatics/btq559

Moran, B. M., Payne, C. Y., Powell, D. L., Iverson, E. N. K., Donny, A. E., Banerjee, S. M., Langdon, Q. K., Gunn, T. R., Rodriguez-Soto, R. A., Madero, A., Baczenas, J. J., Kleczko, K. M., Liu, F., Matney, R., Singhal, K., Leib, R. D., Hernandez-Perez, O., Corbett-Detig, R., Frydman, J., … Schumer, M. (2024). A lethal mitonuclear incompatibility in complex I of natural hybrids. Nature, 626(7997), 119–127. 10.1038/s41586-023-06895-8

Nei, M. (1972). Genetic distance between populations. The American Naturalist, 106, 283–292. (world). 10.1086/282771

Nguyen, T. N., Cosgrove, E. J., Chen, N., Lehr, N., Lokey, M. G., Beaudry, F. E. G., Fitzpatrick, S. W., Bowman, R., Miller, K. E., Fitzpatrick, J. W., & Clark, A. G. (2026). Florida scrub-jay genomes across space and time reveal impacts of population decline and reduced gene flow. Current Biology, 36(15), 3794–3807.e4. 10.1016/j.cub.2026.06.044

Oka, H.-I., & Chang, W.-T. (1961). Hybrid Swarms Between Wild and Cultivated Rice Species, Oryza perennis and O. sativa. Evolution, 15(4), 418–430. 10.2307/2406310

Paradis, E. (2010). pegas: An R package for population genetics with an integrated–modular approach. Bioinformatics, 26(3), 419–420. 10.1093/bioinformatics/btp696

Pembleton, L. W., Cogan, N. O. I., & Forster, J. W. (2013). StAMPP: An R package for calculation of genetic differentiation and structure of mixed-ploidy level populations. Molecular Ecology Resources, 13(5), 946–952. 10.1111/1755-0998.12129

Peterson, A. T. (1990). Birds of Eagle Mountain, Joshua Tree National Monument, California. Western Birds, 21(3), 127–136.

Peterson, A. T. (1991). Gene flow in scrub jays: Frequency and direction of movement. The Condor, 93(4), 926–934. 10.2307/3247727

Pitelka, F. (1951). Speciation and ecologic distribution in American jays of the genus Aphelocoma. Univ. Calif. Publ. Zool.

Potter, S., Moritz, C., Piggott, M. P., Bragg, J. G., Afonso Silva, A. C., Bi, K., McDonald-Spicer, C., Turakulov, R., & Eldridge, M. D. B. (2024). Museum Skins Enable Identification of Introgression Associated with Cytonuclear Discordance. Systematic Biology, 73(3), 579–593. 10.1093/sysbio/syae016

Poullet, M., & Orlando, L. (2020). Assessing DNA Sequence Alignment Methods for Characterizing Ancient Genomes and Methylomes. Frontiers in Ecology and Evolution, 8. 10.3389/fevo.2020.00105

Provost, K. L., Mauck III, W. M., & Smith, B. T. (2018). Genomic divergence in allopatric Northern Cardinals of the North American warm deserts is linked to behavioral differentiation. Ecology and Evolution, 8(24), 12456–12478. 10.1002/ece3.4596

Provost, K. L., Myers, E. A., & Smith, B. T. (2021). Community phylogeographic patterns reveal how a barrier filters and structures taxa in North American warm deserts. Journal of Biogeography, 48(6), 1267–1283. 10.1111/jbi.14115

Raxworthy, C. J., & Smith, B. T. (2021). Mining museums for historical DNA: Advances and challenges in museomics. Trends in Ecology & Evolution, 36(11), 1049–1060. 10.1016/j.tree.2021.07.009

Robinson, J. A., Bowie, R. C. K., Dudchenko, O., Aiden, E. L., Hendrickson, S. L., Steiner, C. C., Ryder, O. A., Mindell, D. P., & Wall, J. D. (2021). Genome-wide diversity in the California condor tracks its prehistoric abundance and decline. Current Biology, 31(13), 2939–2946.e5. 10.1016/j.cub.2021.04.035

Robles, N. V., Moran, B. M., Rodríguez Barrera, M. J., Jofre, G. I., Gunn, T., Iverson, E. N. K., Beskid, S., Baczenas, J. J., Sedghifar, A., Andolfatto, P., Powell, D. L., Brandvain, Y., Havird, J. C., Rosenthal, G. G., & Schumer, M. (2025). Admixture Mapping Reveals Evidence for Multiple Mitonuclear Incompatibilities in Swordtail Fish Hybrids. Molecular Ecology, 34(22), e70106. 10.1111/mec.70106

Rodriguez, Z. B., Perkins, S. L., & Austin, C. C. (2018). Multiple origins of green blood in New Guinea lizards. Science Advances, 4(5), eaao5017. 10.1126/sciadv.aao5017

Rodríguez-Ramilo, S. T., & Wang, J. (2012). The effect of close relatives on unsupervised Bayesian clustering algorithms in population genetic structure analysis. Molecular Ecology Resources, 12(5), 873–884. 10.1111/j.1755-0998.2012.03156.x

Romero, F. G., Beaudry, F. E. G., Hovmand Warner, E., Nguyen, T. N., Fitzpatrick, J. W., & Chen, N. (2024). A new high-quality genome assembly and annotation for the threatened Florida Scrub-Jay (Aphelocoma coerulescens). G3 Genes|Genomes|Genetics, 14(12), jkae232. 10.1093/g3journal/jkae232

Rowe, K. C., Singhal, S., Macmanes, M. D., Ayroles, J. F., Morelli, T. L., Rubidge, E. M., Bi, K., & Moritz, C. C. (2011). Museum genomics: Low-cost and high-accuracy genetic data from historical specimens. Molecular Ecology Resources, 11(6), 1082–1092. 10.1111/j.1755-0998.2011.03052.x

Sackton, T. B., & Clark, N. (2019). Convergent evolution in the genomics era: New insights and directions. Philosophical Transactions of the Royal Society B: Biological Sciences, 374(1777), 20190102. 10.1098/rstb.2019.0102

Salis, A. T., Ali, N., Karmakar, S., Kaur, J., Smith, B. T., & Raxworthy, C. J. (2026). A Comparative Survey of Historical DNA Degradation From Vertebrate Museum Specimens: Unexpected Utility of Fluid-Preserved Specimens. Molecular Ecology Resources, 26(7), e70206. 10.1111/1755-0998.70206

Schumer, M., Powell, D. L., & Corbett-Detig, R. (2020). Versatile simulations of admixture and accurate local ancestry inference with mixnmatch and ancestryinfer. Molecular Ecology Resources, 20(4), 1141–1151. 10.1111/1755-0998.13175

Semple Delaney, K., & Cheek, R. G. (2022). Island Scrub-Jay (Aphelocoma insularis), version 2.0. In Birds of the World (S. M. Billerman, Editor). Cornell Lab of Ornithology. 10.2173/bow.issjay.02

Settlecowski, A. E., Marks, B. D., & Manthey, J. D. (2023). Library preparation method and DNA source influence endogenous DNA recovery from 100-year-old avian museum specimens. Ecology and Evolution, 13(8), e10407. 10.1002/ece3.10407

Shannon, T. J., Grouw, H. van, & Collinson, J. M. (2025). Genetic and morphological analysis shows the Nechisar Nightjar is a hybrid (p. 2025.04.08.647728). bioRxiv. 10.1101/2025.04.08.647728

Sharo, A. G., Supple, M. A., Cabrera, R., Seligmann, W. E., Sacco, S., Columbus, C. D., Pearse, D. E., Shapiro, B., & Garza, J. C. (2025). Recent Adaptation in a Threatened Salmonid Revealed by Museum Genomics. Molecular Ecology, 34(18), e70063. 10.1111/mec.70063

Sibley, C. G. (1954). Hybridization in the Red-Eyed Towhees of Mexico. Evolution, 8(3), 252–290. 10.2307/2405443

Silva, G. A. A., Harder, A. M., Kirksey, K. B., Mathur, S., & Willoughby, J. R. (2024). Detectability of runs of homozygosity is influenced by analysis parameters and population-specific demographic history. PLOS Computational Biology, 20(10), e1012566. 10.1371/journal.pcbi.1012566

Stayton, C. T. (2015). What does convergent evolution mean? The interpretation of convergence and its implications in the search for limits to evolution. Interface Focus, 5(6), 20150039. 10.1098/rsfs.2015.0039

Stern, D. L. (2013). The genetic causes of convergent evolution. Nature Reviews Genetics, 14(11), 751–764. 10.1038/nrg3483

Stoffel, M. A., Johnston, S. E., Pilkington, J. G., & Pemberton, J. M. (2021). Genetic architecture and lifetime dynamics of inbreeding depression in a wild mammal. Nature Communications, 12(1), 2972. 10.1038/s41467-021-23222-9

Strimas-Mackey, M., Ligocki, S., Auer, T., & Fink, D. (2021). Ebirdst: Tools for loading, plotting, mapping and analysis of eBird Status and Trends data products. R package version 1.0.0. https://cornelllabofornithology.github.io/ebirdst/ [Computer software]. https://cornelllabofornithology.github.io/ebirdst/authors.html#citation

Summers, J., Cosgrove, E. J., Bowman, R., Fitzpatrick, J. W., & Chen, N. (2024). Density dependence maintains long-term stability despite increased isolation and inbreeding in the Florida Scrub-Jay. Ecology Letters, 27(12), e14483. 10.1111/ele.14483

Tallmon, D. A., Luikart, G., & Waples, R. S. (2004). The alluring simplicity and complex reality of genetic rescue. Trends in Ecology & Evolution, 19(9), 489–496. 10.1016/j.tree.2004.07.003

Thorvaldsdóttir, H., Robinson, J. T., & Mesirov, J. P. (2013). Integrative Genomics Viewer (IGV): High-performance genomics data visualization and exploration. Briefings in Bioinformatics, 14(2), 178–192. 10.1093/bib/bbs017

Tims, A. R., Unmack, P. J., Hammer, M. P., Brown, C., Adams, M., & McGee, M. D. (2024). Museum Genomics Reveals the Hybrid Origin of an Extinct Crater Lake Endemic. Systematic Biology, 73(3), 506–520. 10.1093/sysbio/syae017

Tsai, W. L. E., Mota-Vargas, C., Rojas-Soto, O., Bhowmik, R., Liang, E. Y., Maley, J. M., Zarza, E., & McCormack, J. E. (2019). Museum genomics reveals the speciation history of *Dendrortyx* wood-partridges in the Mesoamerican highlands. Molecular Phylogenetics and Evolution, 136, 29–34. 10.1016/j.ympev.2019.03.017

Tsai, W. L. E., Schedl, M. E., Maley, J. M., & McCormack, J. E. (2020). More than skin and bones: Comparing extraction methods and alternative sources of DNA from avian museum specimens. Molecular Ecology Resources, 20(5), 1220–1227. 10.1111/1755-0998.13077

Wells, P. V., & Berger, R. (1967). Late Pleistocene History of Coniferous Woodland in the Mohave Desert. Science, 155(3770), 1640–1647. 10.1126/science.155.3770.1640

Whiteley, A. R., Fitzpatrick, S. W., Funk, W. C., & Tallmon, D. A. (2015). Genetic rescue to the rescue. Trends in Ecology & Evolution, 30(1), 42–49. 10.1016/j.tree.2014.10.009

Wickham, H., Chang, W., Henry, L., Pedersen, T. L., Takahashi, K., Wilke, C., Woo, K., Yutani, H., & Dunnington, D. (2020). ggplot2: Create elegant data visualisations using the grammar of graphics (Version R package, version 3.3.2) [R package, version 3.3.2]. https://CRAN.R-project.org/package=ggplot2

Winker, K. (2010). Chapter 1: Subspecies Represent Geographically Partitioned Variation, A Gold Mine of Evolutionary Biology, and a Challenge for Conservation - Las Subespecies Representan Variación Estructurada Geográficamente, una Mina de Oro de la Biología Evolutiva y un Desafío para la Conservación. Ornithological Monographs, 67(1), 6–23. 10.1525/om.2010.67.1.6

Wood, A. W., Szpiech, Z. A., Lovette, I. J., Smith, B. T., & Toews, D. P. L. (2023). Genomes of the extinct Bachman’s warbler show high divergence and no evidence of admixture with other extant Vermivora warblers. Current Biology, 33(13), 2823–2829.e4. 10.1016/j.cub.2023.05.058

Woolfenden, G. E., & Fitzpatrick, J. W. (2020). Florida Scrub-Jay (Aphelocoma coerulescens), version 1.0. In Birds of the World (A. F. Poole and F. B. Gill, Editors). Cornell Lab of Ornithology. 10.2173/bow.flsjay.01

Wright, E. S. (2024). Fast and Flexible Search for Homologous Biological Sequences with DECIPHER v3. 16.

Yan, L.-J., Burgess, K. S., Milne, R., Fu, C.-N., Li, D.-Z., & Gao, L.-M. (2017). Asymmetrical natural hybridization varies among hybrid swarms between two diploid Rhododendron species. Annals of Botany, 120(1), 51–61. 10.1093/aob/mcx039

Yeatts, B., Cheek, R. G., Mouton, J. C., Pesendorfer, M. B., Morrison, S. A., Sillett, T. S., & Ghalambor, C. K. (2025). Stable Isotope Composition of Feathers and Foraging Behavior Parallel Bill Shape Divergence of Island Scrub-Jays (Aphelocoma insularis) in Pine and Oak Habitats. Western North American Naturalist, 85(2), 280–292. 10.3398/064.085.0214

