## Supplemental Figures S1-S15 for "The contrasting evolutionary forces of isolation and introgression shape the evolutionary history of the enigmatic subspecies *Aphelocoma californica cana*"

| **Sample ID** | **Sample type** | **Sample**  **locality** | **Sequencing**  **approach** | **Bowtie2**  **CASJ**  **DOC** | **Bowtie2**  **CASJ map**  **percentage** | **bwa**  **CASJ**  **DOC** | **bwa**  **CASJ map**  **percentage** | **Bowtie2**  **FLSJ**  **DOC** | **Bowtie2**  **FLSJ map**  **percentage** | **bwa**  **FLSJ**  **DOC** | **bwa**  **FLSJ map**  **percentage** |
| --- | --- | --- | --- | --- | --- | --- | --- | --- | --- | --- | --- |
| Aph_californica_193641 | frozen tissue | Shasta National Forest | 150bp PE | 15.7 | 96.4 | 17.5 | 98.0 | 15.8 | 96.2 | 17.5 | 98.1 |
| Aph_californica_195411 | frozen tissue | Freeman Canyon | 150bp PE | 22.4 | 97.2 | 25.3 | 98.4 | 22.5 | 97.0 | 25.3 | 98.6 |
| Aph_californica_333971 | frozen tissue | Calaveras County | 150bp PE | 15.9 | 95.2 | 17.3 | 96.9 | 16.1 | 95.1 | 17.5 | 97.1 |
| Aph_californica_334039 | frozen tissue | Orange County | 150bp PE | 26.9 | 93.3 | 29.6 | 95.4 | 27.2 | 93.2 | 29.8 | 95.6 |
| Aph_californica_334041 | frozen tissue | Orange County | 150bp PE | 15.1 | 89.1 | 15.8 | 92.5 | 15.4 | 89.0 | 16.2 | 92.8 |
| Aph_californica_342022 | frozen tissue | Palm Desert | 150bp PE | 19.5 | 95.6 | 21.6 | 97.3 | 19.7 | 95.5 | 21.8 | 97.4 |
| Aph_californica_342053 | frozen tissue | Whale Peak | 150bp PE | 17.9 | 95.9 | 20.1 | 97.7 | 18.0 | 95.8 | 20.1 | 97.8 |
| Aph_californica_342054 | frozen tissue | Whale Peak | 150bp PE | 9.0 | 96.8 | 10.4 | 98.0 | 9.0 | 96.6 | 10.5 | 98.0 |
| Aph_californica_342072 | frozen tissue | San Diego County | 150bp PE | 6.8 | 94.5 | 7.1 | 96.9 | 6.9 | 94.2 | 7.1 | 97.0 |
| Aph_californica_343436 | frozen tissue | Baja California Sur | 150bp PE | 26.1 | 96.2 | 28.5 | 97.5 | 26.4 | 96.1 | 28.7 | 97.7 |
| Aph_californica_56723 | toepad | Chilao campground | 50bp PE | 9.6 | 75.7 | 14.3 | 96.8 | 9.2 | 73.5 | 14.4 | 96.9 |
| Aph_californica_65019 | toepad | Oxy campus | 50bp PE | 9.7 | 77.7 | 14.0 | 97.5 | 9.4 | 75.5 | 14.1 | 97.5 |
| Aph_californica_65020 | toepad | Altadena | 50bp PE | 9.4 | 76.9 | 14.0 | 97.7 | 9.1 | 74.7 | 14.1 | 97.7 |
| Aph_californica_93535 | toepad | Eagle Mountain | 50bp PE | 10.1 | 72.2 | 15.4 | 93.1 | 9.8 | 70.2 | 15.5 | 93.2 |
| Aph_californica_94204 | toepad | Eagle Mountain | 50bp PE | 7.6 | 78.1 | 10.7 | 97.0 | 7.3 | 76.0 | 10.8 | 97.0 |
| Aph_californica_94205 | toepad | Eagle Mountain | 50bp PE | 10.0 | 76.1 | 14.9 | 97.1 | 9.7 | 74.1 | 15.0 | 97.1 |
| Aph_woodhouseii_19203 | toepad | Durango | 50bp PE | 10.7 | 77.6 | 15.2 | 97.1 | 10.4 | 75.9 | 15.3 | 97.2 |
| Aph_woodhouseii_27904 | toepad | Jalisco | 50bp PE | 9.0 | 77.1 | 13.2 | 97.4 | 8.8 | 75.5 | 13.4 | 97.5 |
| Aph_woodhouseii_334080 | frozen tissue | Kingman | 150bp PE | 24.3 | 90.7 | 25.9 | 93.3 | 24.7 | 90.8 | 26.4 | 93.6 |
| Aph_woodhouseii_334081 | frozen tissue | Kingman | 150bp PE | 28.4 | 92.5 | 30.4 | 95.0 | 28.9 | 92.5 | 31.0 | 95.3 |
| Aph_woodhouseii_334096 | frozen tissue | Mt. Charleston | 150bp PE | 8.3 | 96.5 | 8.6 | 98.4 | 8.3 | 96.4 | 8.6 | 98.5 |
| Aph_woodhouseii_50478 | toepad | Chihuahua | 50bp PE | 8.8 | 76.4 | 12.2 | 94.6 | 8.6 | 74.7 | 12.3 | 94.7 |
| Aph_woodhouseii_68851 | toepad | New Mexico | 50bp PE | 8.8 | 80.2 | 11.9 | 97.7 | 8.6 | 78.6 | 12.0 | 97.8 |
| Aph_woodhouseii_B-303 | frozen tissue | New Mexico | 50bp PE | 4.7 | 75.6 | 6.5 | 93.3 | 4.7 | 74.1 | 6.7 | 93.6 |

**Table S1**. Table displaying depth of coverage (“DOC”) and percentage of reads mapping (“map percentage”) for each sample depending on whether the reference genome used was the California Scrub-jay (CASJ) or the Florida Scrub-jay (FLSJ) and whether the program used for read-mapping was *bwa* or *Bowtie2*. Column ‘Sample ID’ corresponds to the unique ID used in the vcf file for a given sample, which includes the species name and the catalog number for the given sample (see Table 1 for further information). Depth of coverage was calculated post-filtering, on the final BAM file.

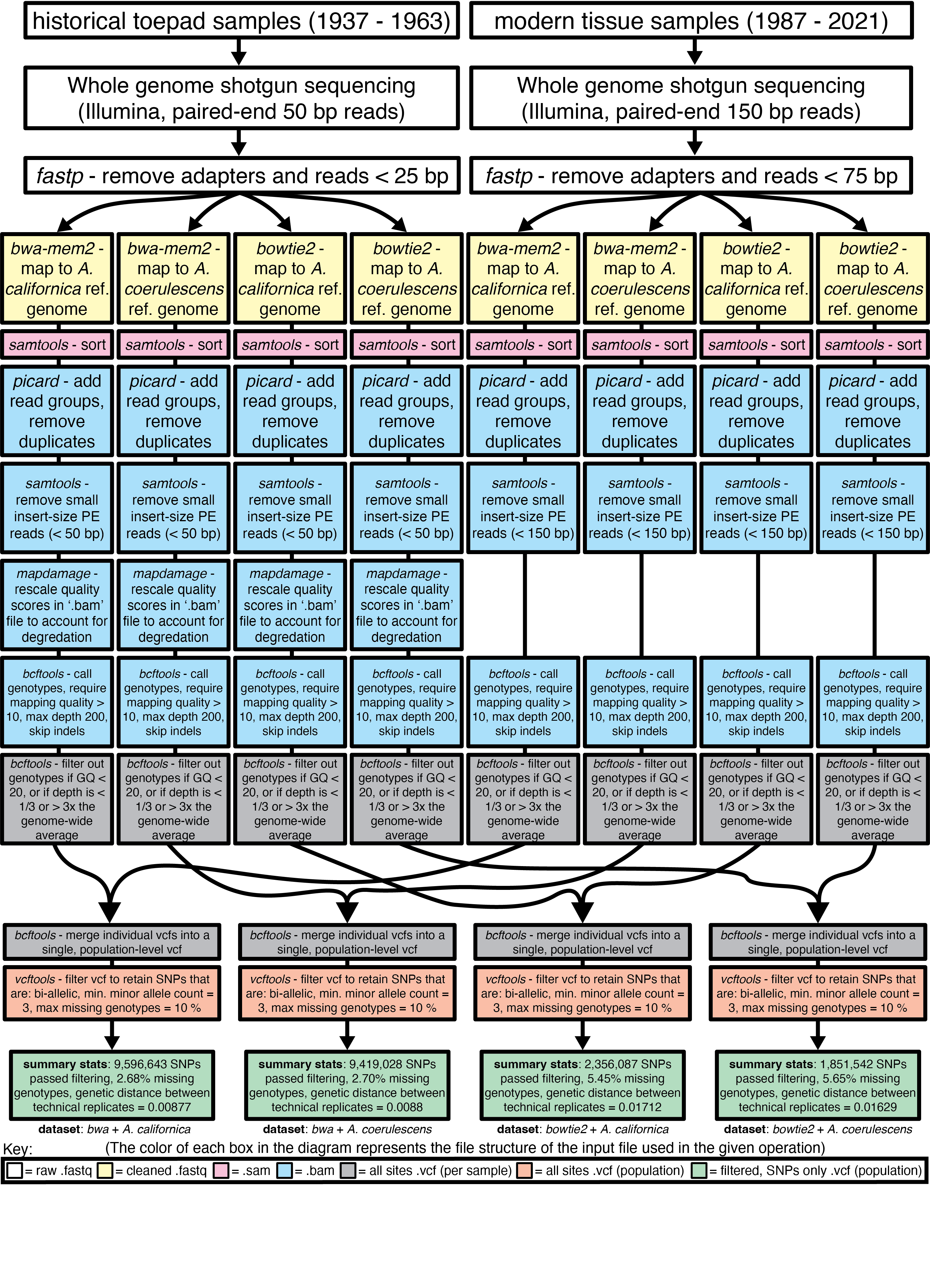

**Figure S1**. Flowchart outlining the entire bioinformatic processing pipeline.

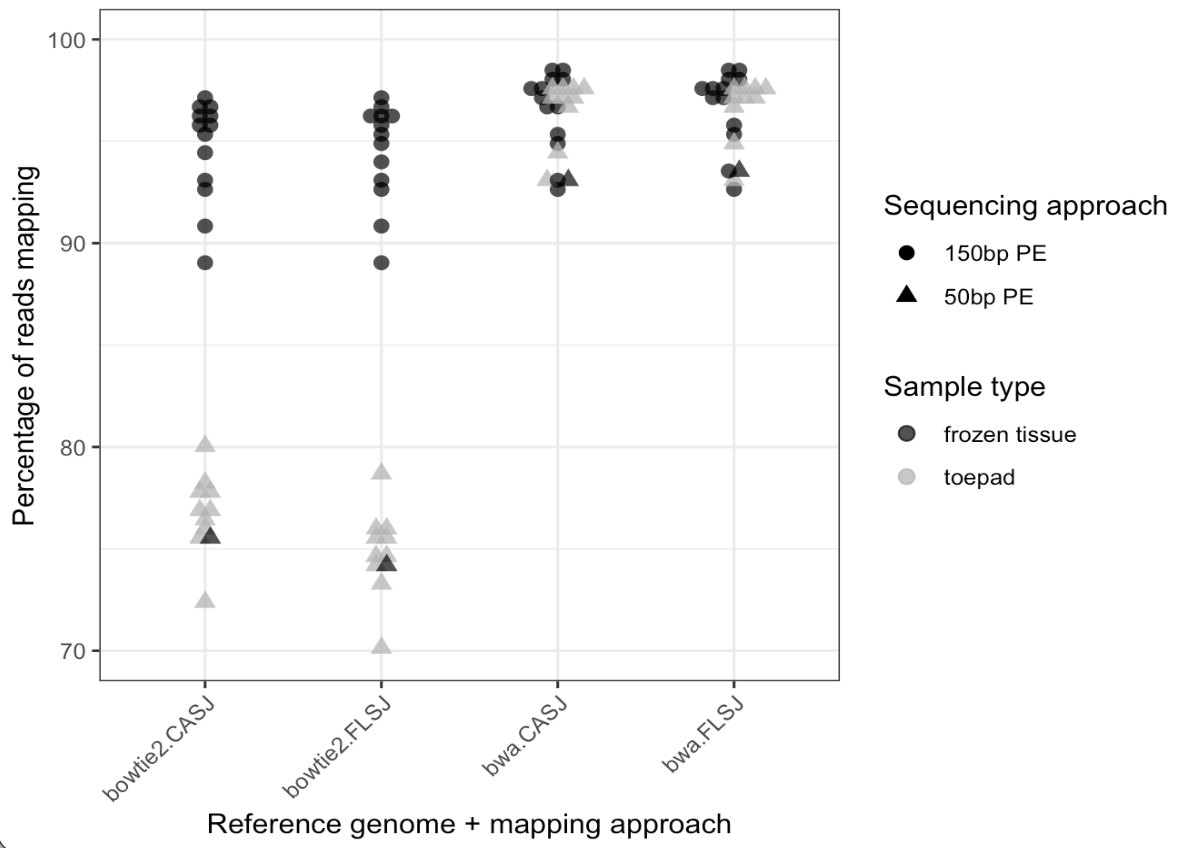

**Figure S2**. Dot plot showing the percentage of reads mapping to the reference genome on the y-axis. Each dot represents a single sample, and each sample is shown four times, once for each of the four discrete approaches to read mapping, which are shown on the x-axis. The four categories on the x-axis are labeled based on the read-mapper used (i.e., *Bowtie2* vs. *bwa*) and the reference genome used (i.e., California Scrub-jay-CASJ vs. Florida Scrub-jay-FLSJ). Each dot is color-coded according to whether it was derived from frozen tissue (black) or dried toepad skin (gray). Each dot is shaped according to whether the given sample was sequenced using 150 base-pair (bp) paired end (PE) or 50 base-pair (bp) paired end (PE) sequencing.

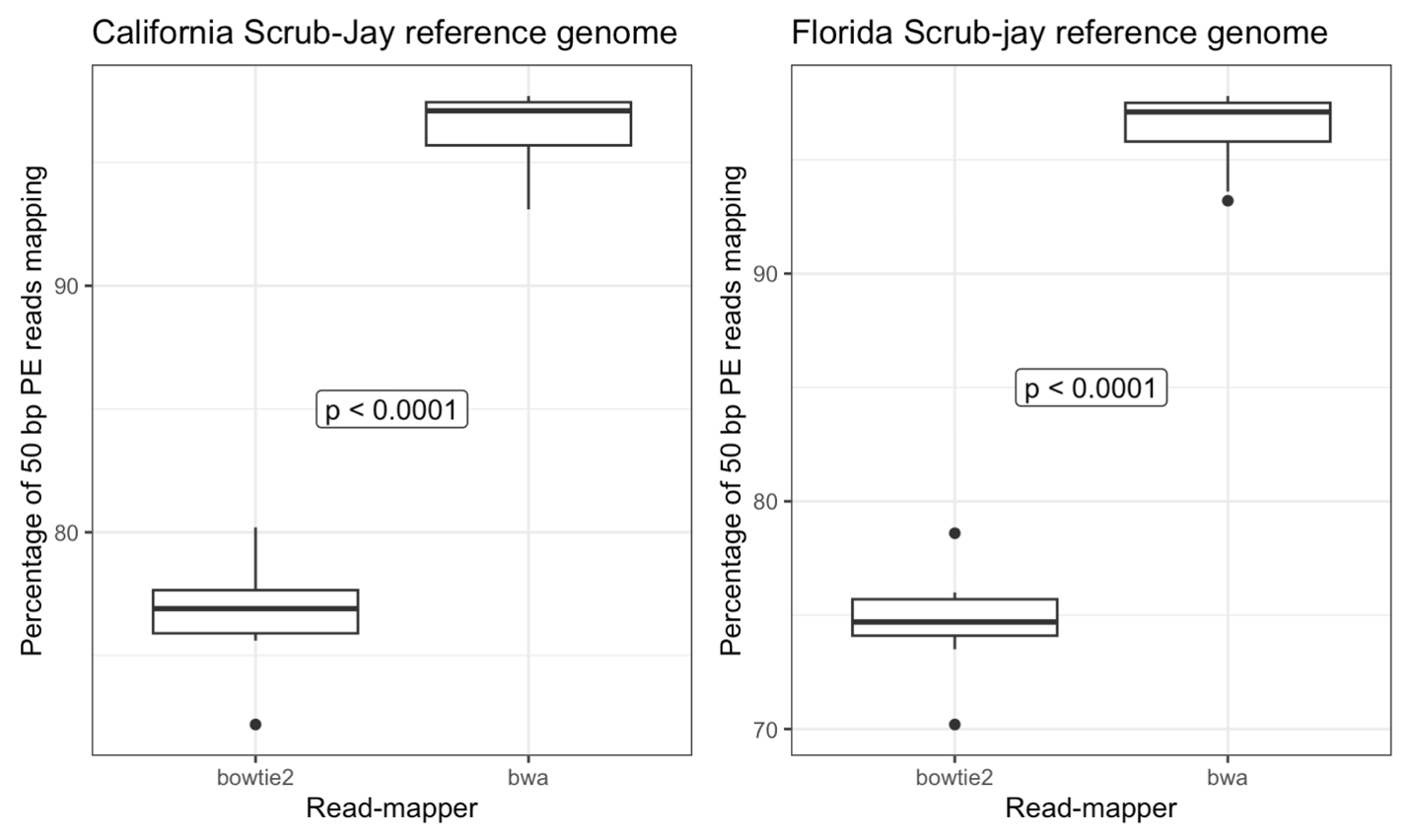

**Figure S3.** Regardless of the reference genome used, *Bowtie2* maps a significantly smaller proportion of the 50 base-pair (bp) paired end (PE) reads than *bwa*. The P-value displayed in each panel is the result of a two-sample t-test between the two groups.

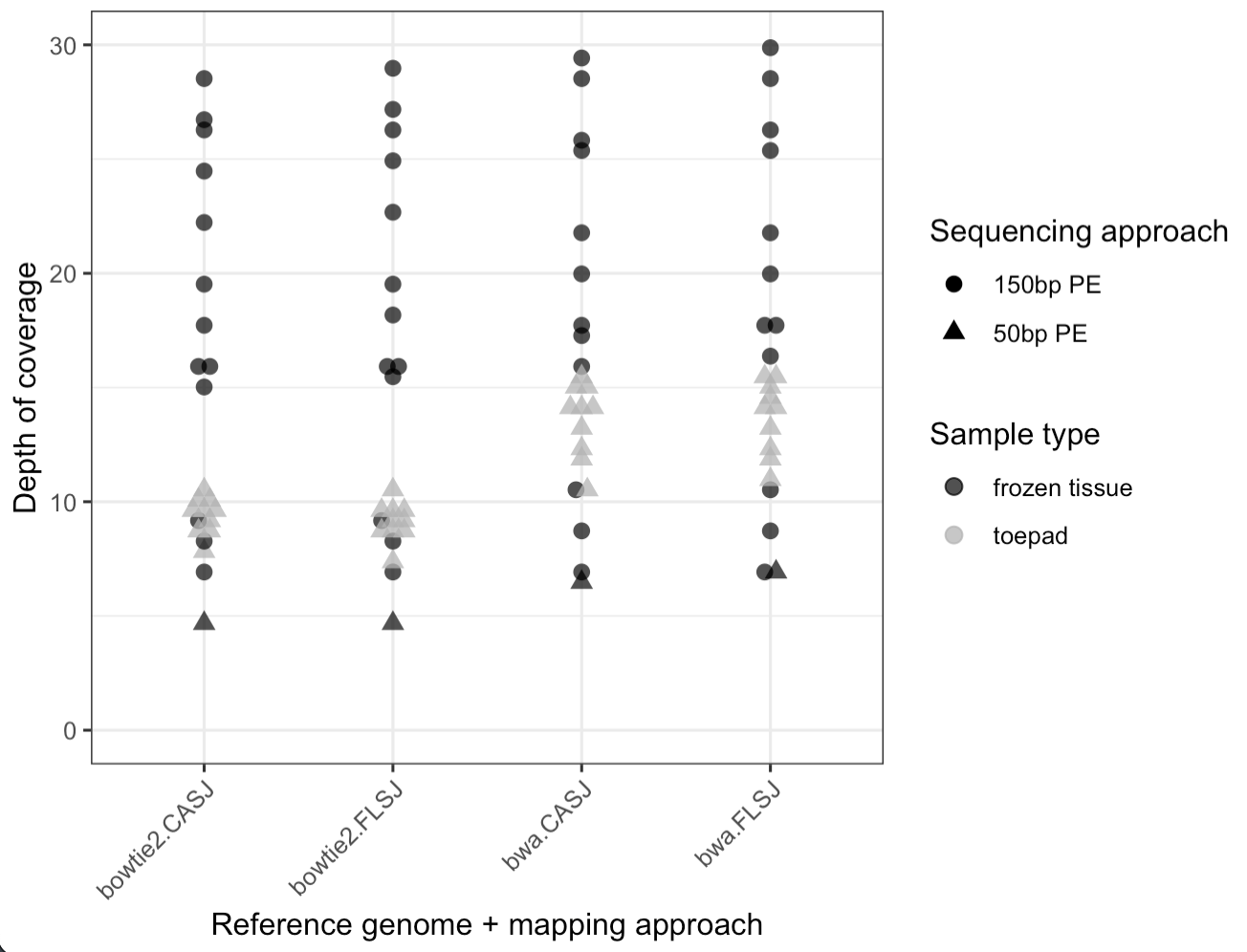

**Figure S4.** Dot plot showing the aligned depth of coverage on the y-axis. Each dot represents a single sample, and each sample is shown four times, once for each of the four discrete approaches to read mapping, which are shown on the x-axis. The four categories on the x-axis are labeled based on the read-mapper used (i.e., *Bowtie2* vs. *bwa*) and the reference genome used (i.e., California Scrub-jay-CASJ vs. Florida Scrub-jay-FLSJ). Each dot is color-coded according to whether it was derived from frozen tissue (black) or dried toepad skin (gray). Each dot is shaped according to whether the sample was sequenced using 150 base-pair (bp) paired end (PE) or 50 base-pair (bp) paired end (PE) sequencing.

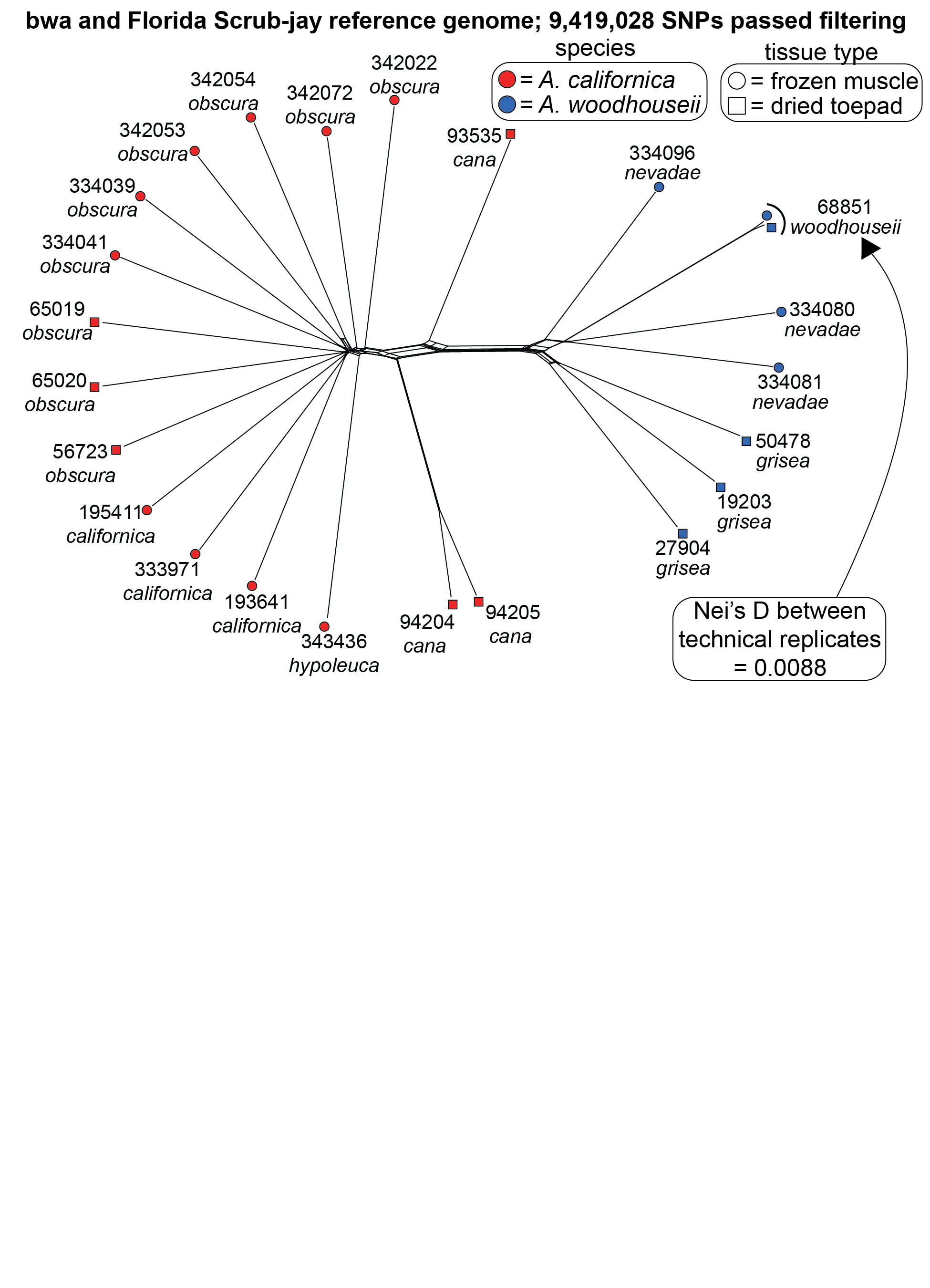

**Figure S5**. Unrooted phylogenetic network showing the genetic distance (Nei’s D) between all samples including two technical replicates of sample 68851 derived from different tissue types (i.e., frozen muscle versus dried toepad skin). All samples mapped using *bwa* to the Florida Scrub-jay (FLSJ) reference genome.

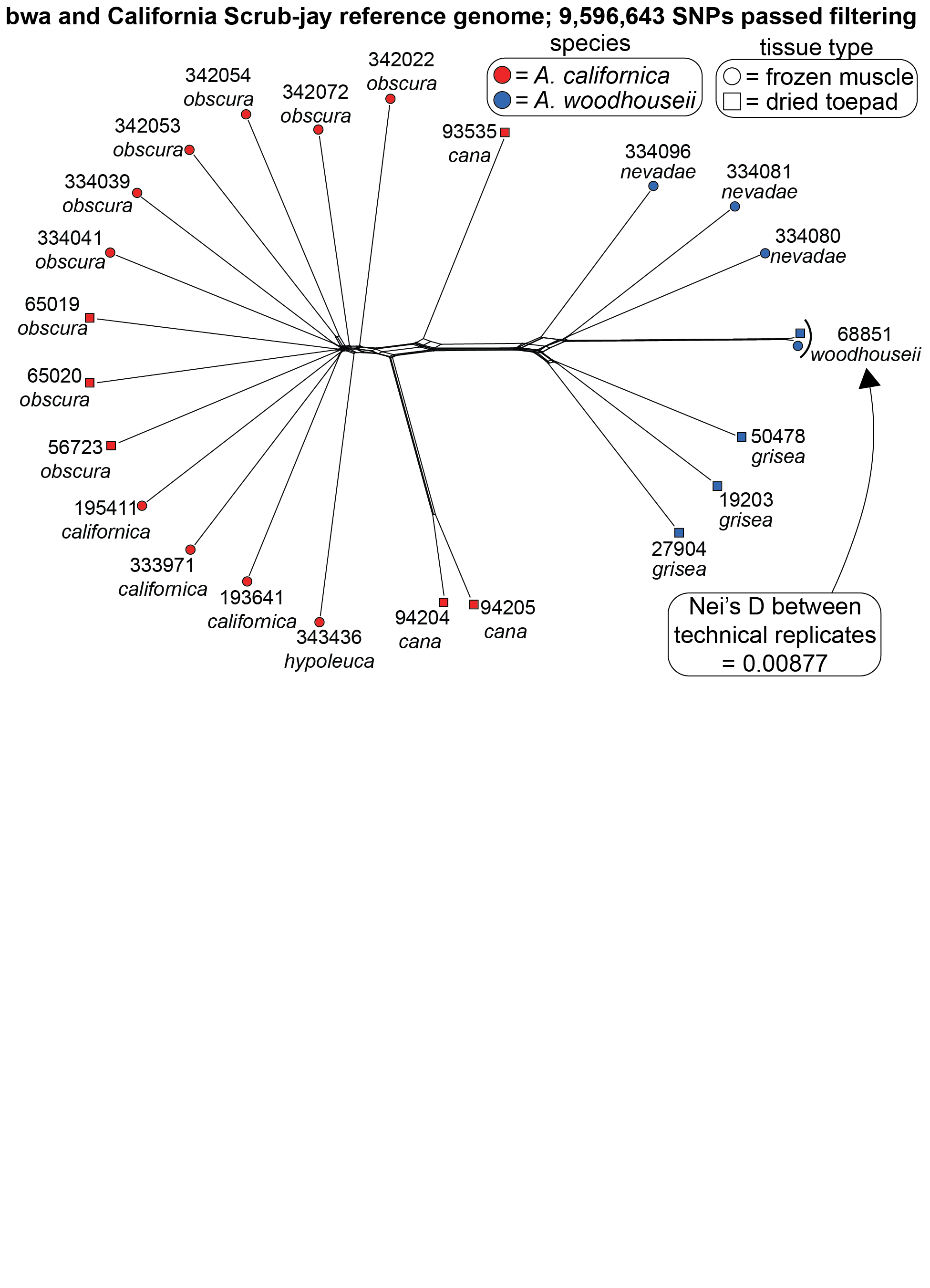

**Figure S6**. Unrooted phylogenetic network showing the genetic distance (Nei’s D) between all samples including two technical replicates of sample 68851 derived from different tissue types (i.e., frozen muscle versus dried toepad skin). All samples mapped using *bwa* to the California Scrub-jay (CASJ) reference genome.

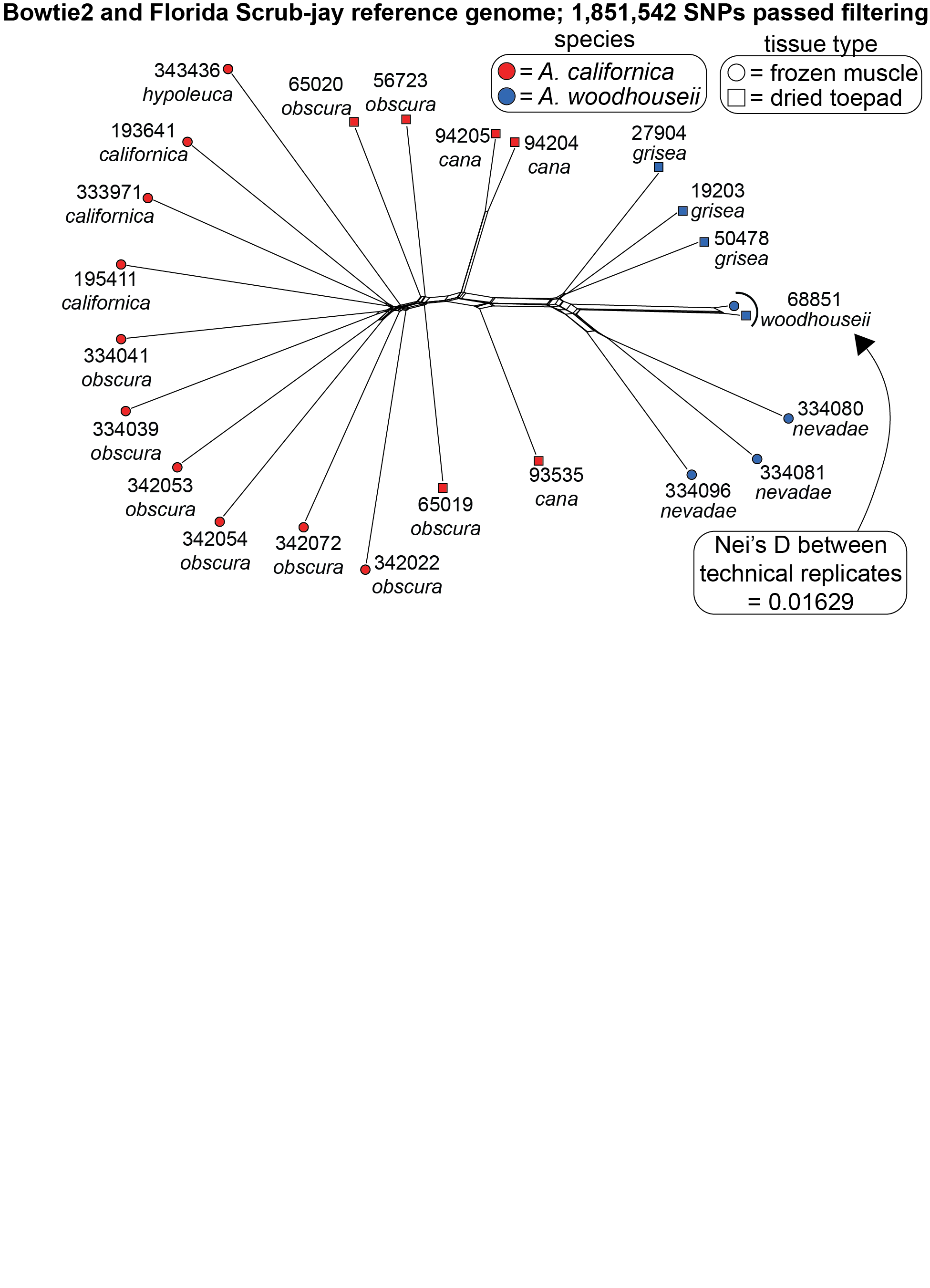

**Figure S7**. Unrooted phylogenetic network showing the genetic distance (Nei’s D) between all samples including two technical replicates of sample 68851 derived from different tissue types (i.e., frozen muscle versus dried toepad skin). All samples mapped using *Bowtie2* to the Florida Scrub-jay (FLSJ) reference genome.

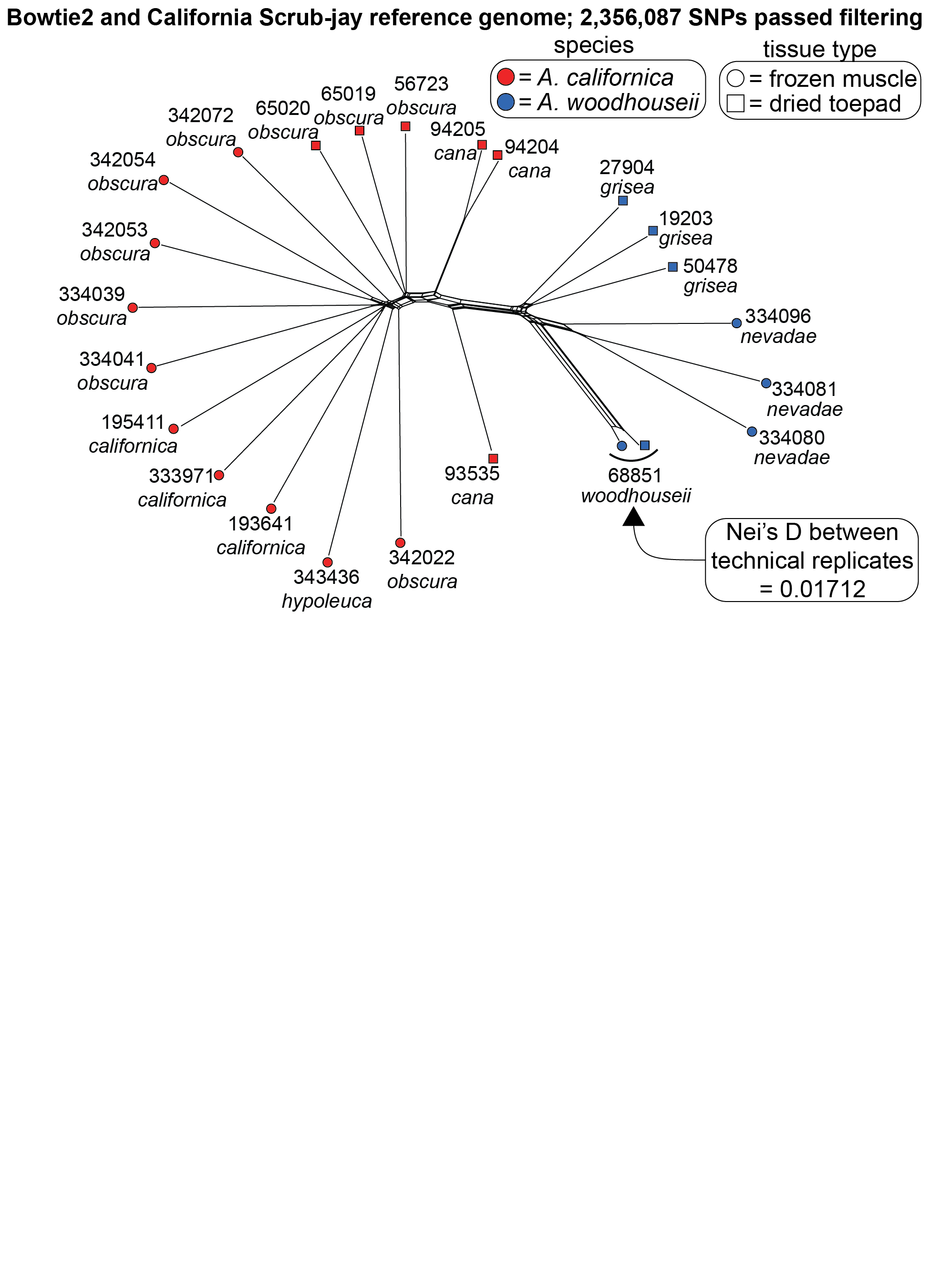

**Figure S8**. Unrooted phylogenetic network showing the genetic distance (Nei’s D) between all samples including two technical replicates of sample 68851 derived from different tissue types (i.e., frozen muscle versus dried toepad skin). All samples mapped using *Bowtie2* to the California Scrub-jay (CASJ) reference genome.

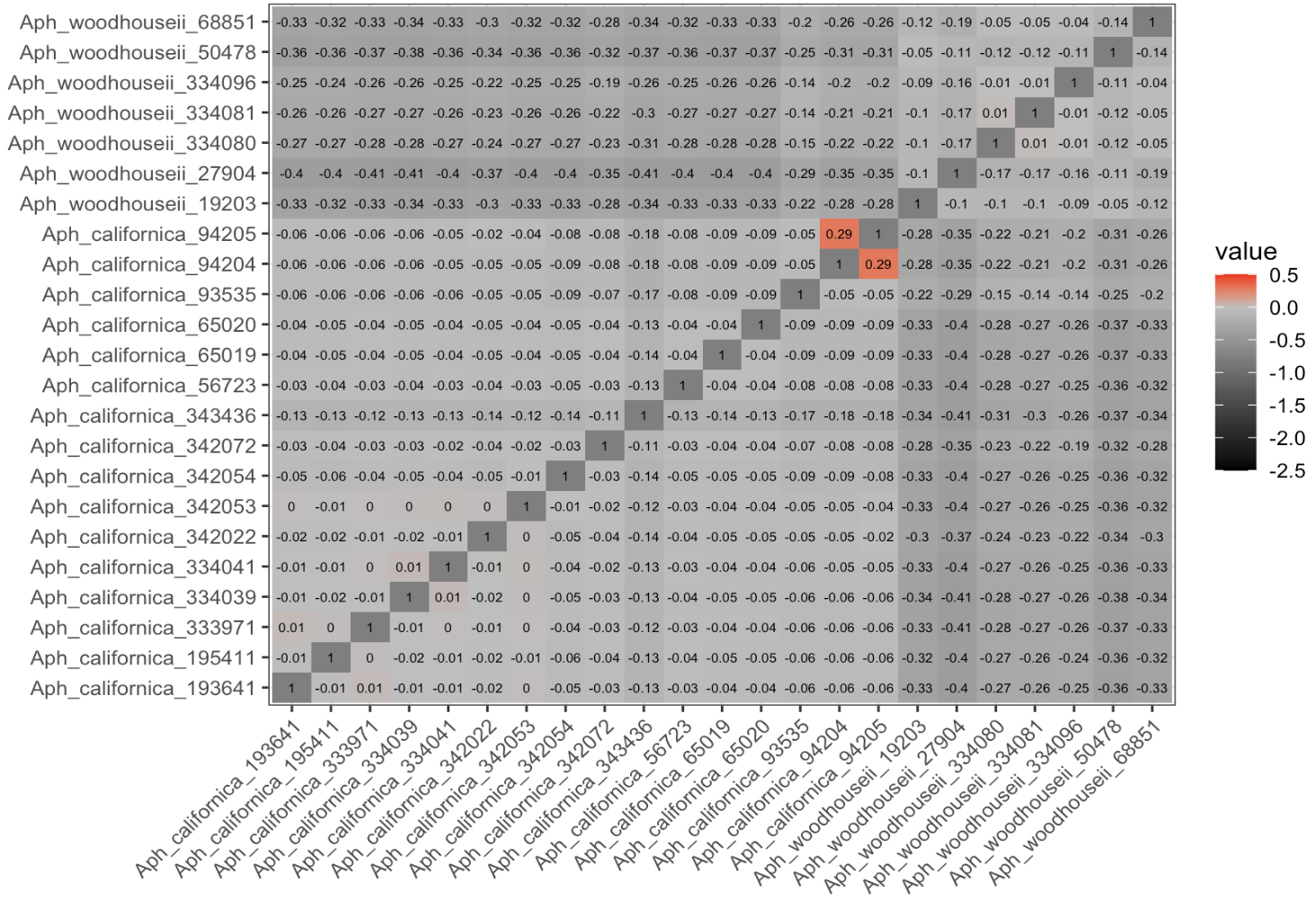

**Figure S9**. Table showing pairwise kinship estimates between all 23 of the samples included in this genomic dataset. Kinship coefficients were estimated using Plink’s KING Robust Kinship Estimator. Identical/duplicated samples are expected to show a pairwise kinship coefficient of ~0.5, first-degree relations (e.g., parent – offspring, or full siblings) have an expected kinship coefficient of ~0.25, second-degree relations (e.g., grandparent – grandchild, or half sibling) have an expected kinship coefficient of ~0.125, and unrelated individuals in an outbred population have an expected kinship coefficient of ~0.

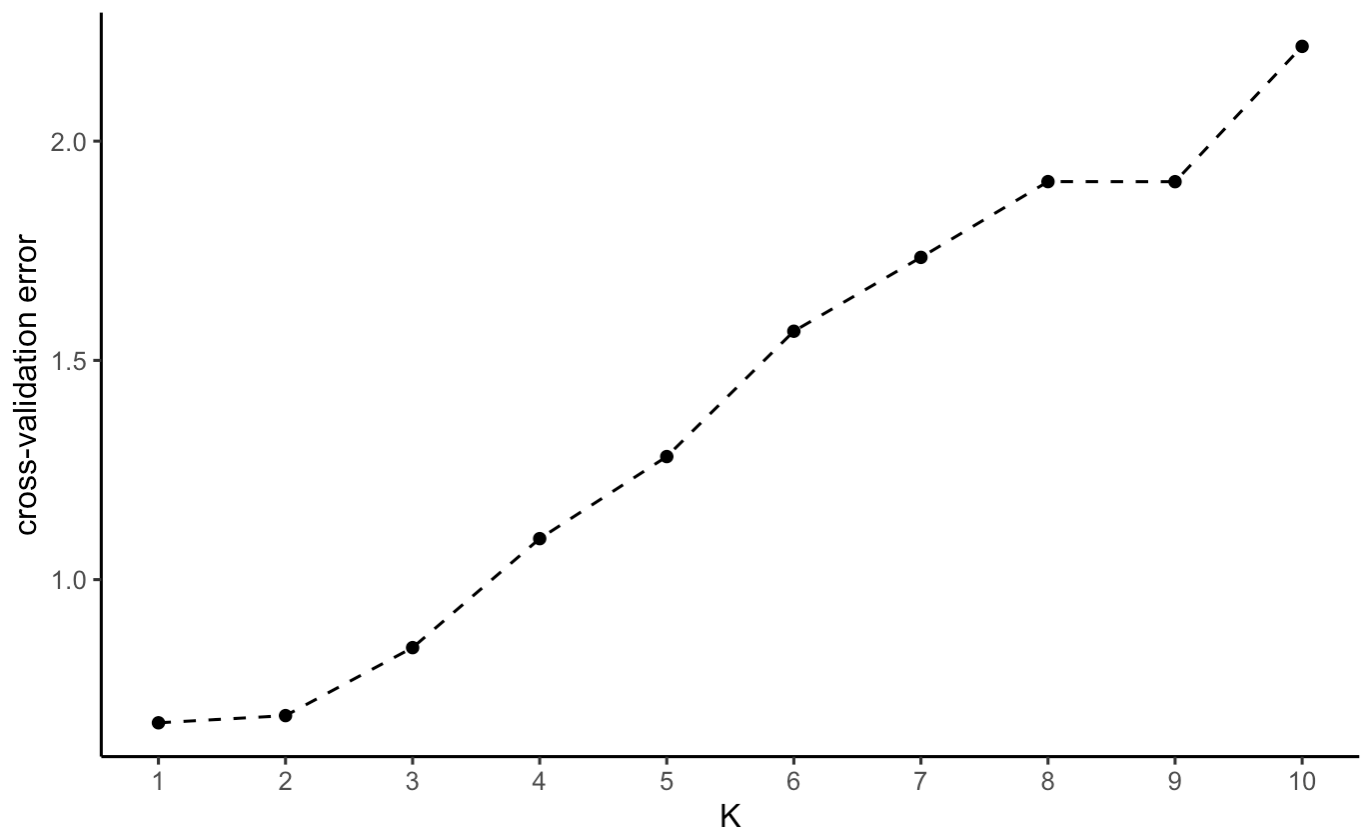

**Figure S10**. Dot plot displaying the cross-validation error for each value of K, which corresponds to the number of discrete ancestry bins allowed in *ADMIXTURE*. Lower values for cross-validation error suggest better model fit. Because K = 1 was the best fit, but uninformative, K = 2 results were presented in the main text.

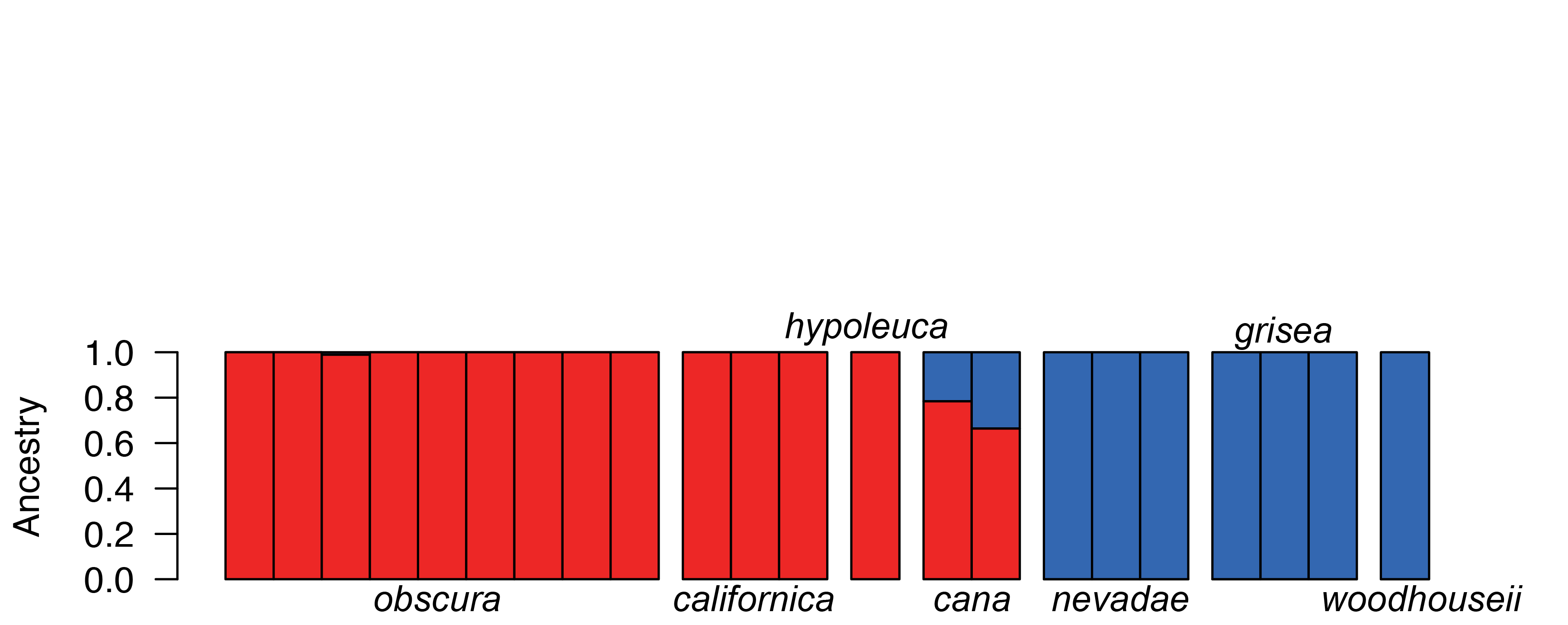

**Figure S11**. Individual ancestry assignments from *ADMIXTURE* after removing one of the two closely related individuals in our dataset (92404). These ancestry proportions closely mirror the results from the dataset with all samples included (Fig. 1C), demonstrating that the inclusion of two closely related individuals in the analysis shown in the main text does not bias our results.

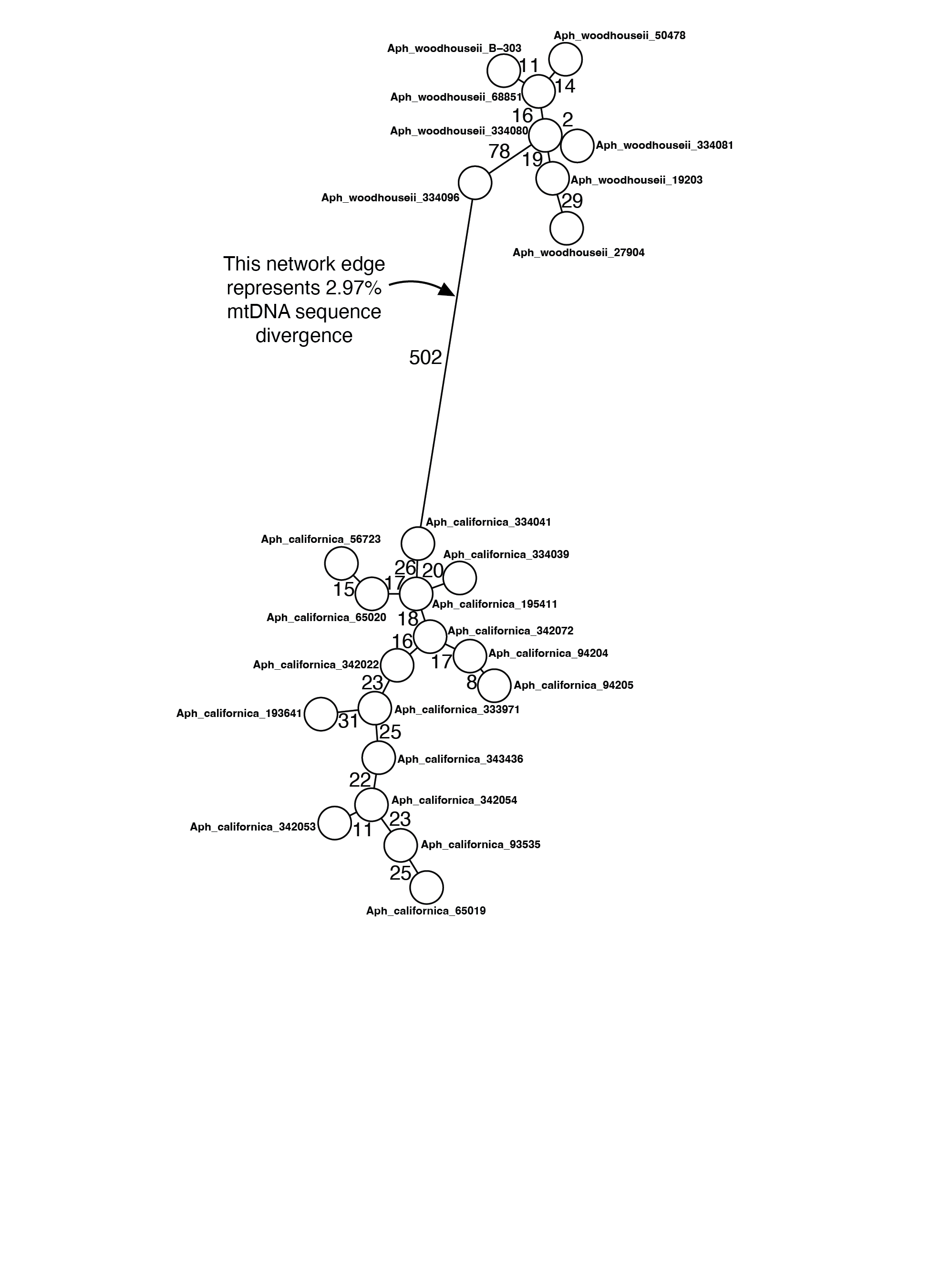

**Figure S12.** Haplotype network created from a 16,916 base-pair alignment spanning the entire mitogenome. Each open circle in the network represents the haplotype of a single individual, and the lines connecting each haplotype are proportional to the number of mutations separating those individuals. The number next to each line specifies the exact number of mutations represented by that step.

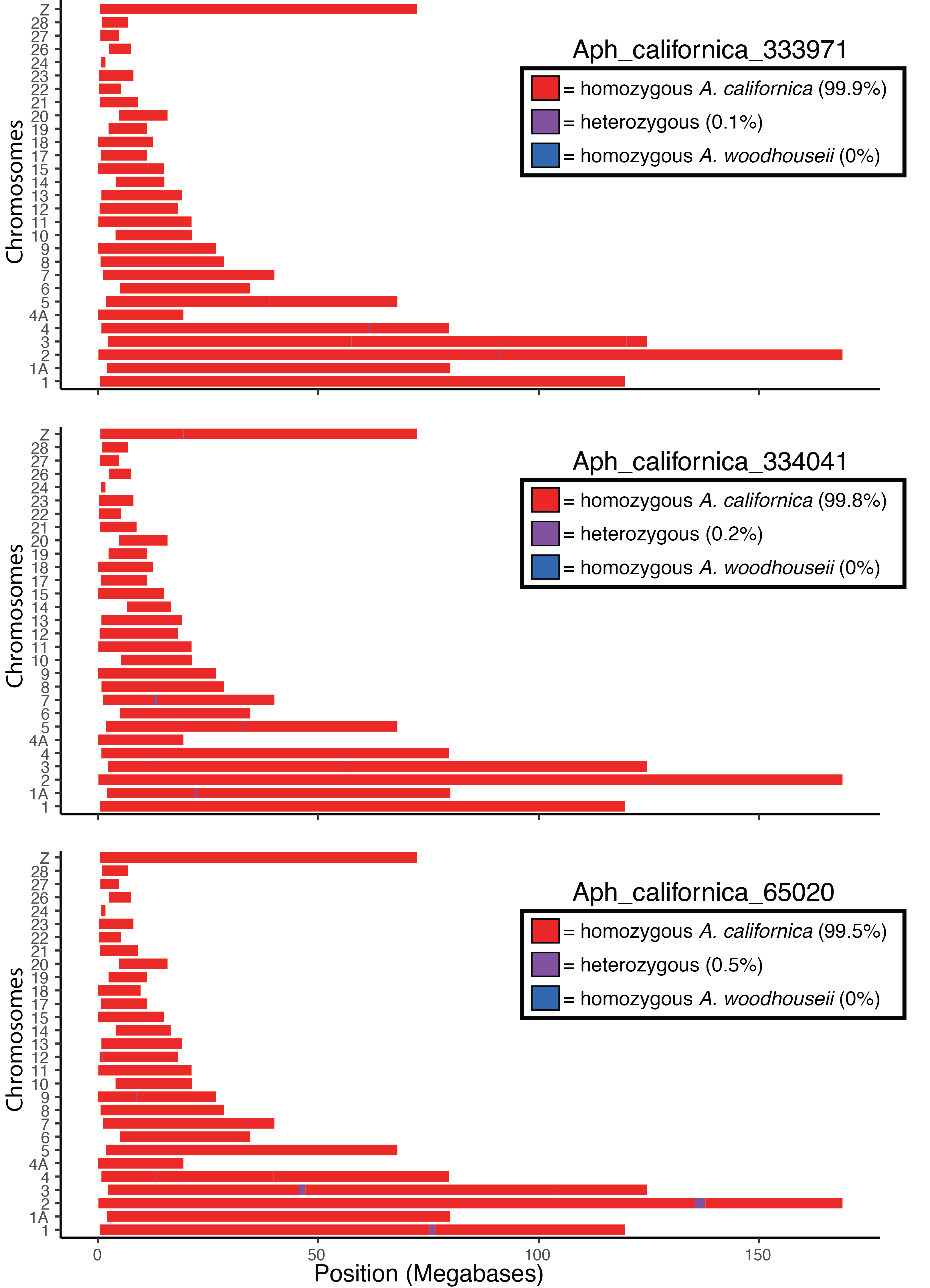

**Figure S13.** Bar charts representing each named chromosome in the reference genome. Bars are color-coded according to local ancestry inference. Chromosomes appear unaligned because ancestry inference begins at the first ancestry informative marker on each chromosome, and ends at the last ancestry informative marker, without being extended to the ends of each scaffold. This test demonstrates high accuracy (99.5% – 99.9%) in ancestry assignment based on the expectation of 100% homozygous *A. californica* ancestry in these individuals.

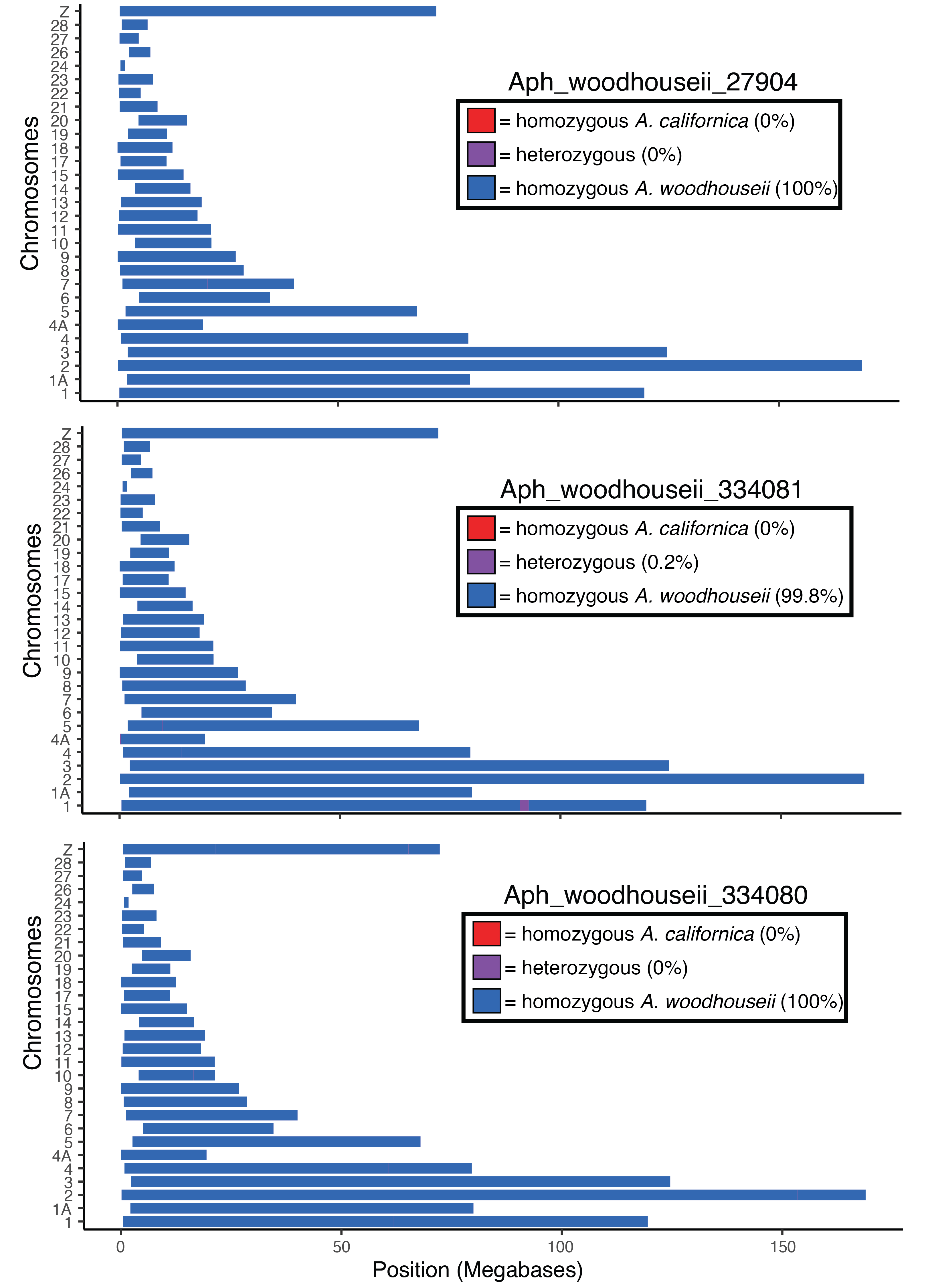

**Figure S14.** Bar charts representing each named chromosome in the reference genome. Bars are color-coded according to local ancestry inference. This test demonstrates incredibly high accuracy (99.8% – 100%) in ancestry assignments based on the expectation of 100% homozygous *A. woodhouseii* ancestry in these individuals.

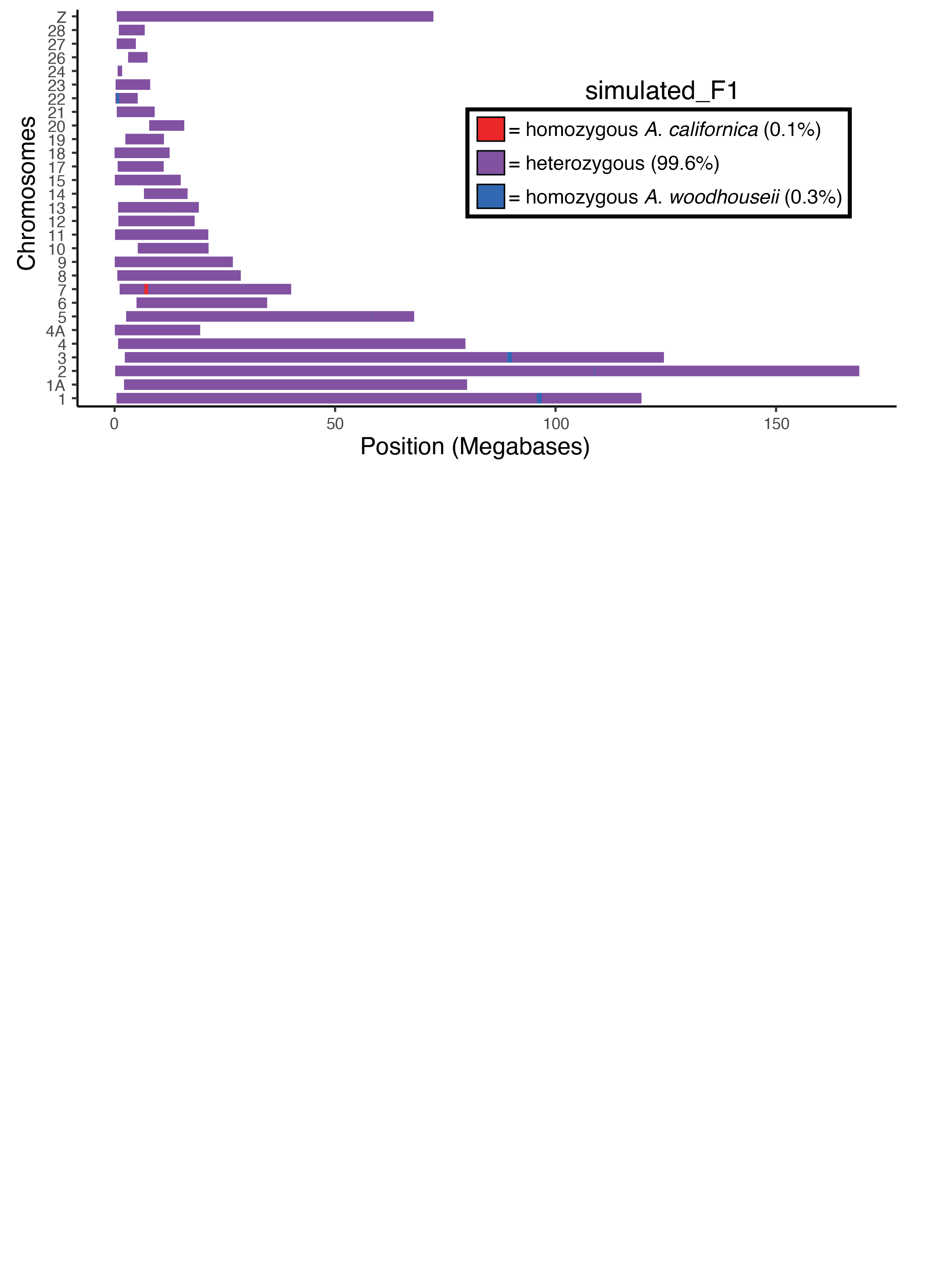

**Figure S15.** Bar charts representing each named chromosome in the reference genome. Bars are color-coded according to local ancestry inference for a single simulated F1 individual, constructed by manually combining the read counts from two pure parental individuals. This test demonstrates incredibly high accuracy (99.6%) in ancestry assignment based on the expectation of 100% heterozygous ancestry in this simulated F1 individual.
